# Structural and biophysical characterization of the essential lipocalin LCN in *Plasmodium falciparum*

**DOI:** 10.64898/2026.11.30.770223

**Authors:** Dante M. Avalos, Lindsey R. F. Backman, Allena M. Goren DePaoli, Mai Nakashima, Khan Tanjid Osman, Gabrielle I. Jack, Hannah R. Grupe, Nozomi Ando, Jared C. Paris, Catherine L. Drennan

## Abstract

Malaria, caused by different species of *Plasmodium* parasites, is responsible for hundreds of thousands of deaths every year with billions of people around the world at risk. Disease pathogenesis occurs when the parasites invade red blood cells. During this cycle the parasite surrounds itself inside the parasitophorous vacuole (PV) and starts to digest the host hemoglobin molecules in the digestive vacuole (DV), releasing free heme. Free heme is toxic to any biological system, and the parasite deploys multiple mechanisms to metabolize the free heme, including heme crystal (hemozoin) formation, in the DV. A putative lipocalin, *Pf*LCN, has been identified as a PV- and DV localized protein and is essential for survival, suggesting *Pf*LCN is a potential target for antimalarial interventions. The function of *Pf*LCN is unknown but has been linked to hemozoin formation. Here we solve an X-ray structure of *Pf*LCN from *Plasmodium falciparum* in a different crystal form from the one previously published structure. The structure shows each protomer contains the expected prototypical lipocalin fold with an empty lipocalin binding pocket. In this new crystal form, dimeric units of *Pf*LCN form a tetrameric unit, which further pack into dodecameric ring-like structures. The circumferences of the dodecameric rings are very hydrophobic whereas the flat faces of the rings and the pore through the ring are hydrophilic. The crystal lattice is made up of repeating dodecameric rings, with hydrophobic ring surfaces packing together. Because dodecameric rings are flat disk-like structures, this packing forms a structure that resembles a wall with pores through it. Additionally, chloride anion sites were identified between two monomers, suggesting chloride may play a role in the oligomerization of *Pf*LCN. Finally, we demonstrate that apo *Pf*LCN can bind either a [4Fe-4S] cluster or a heme molecule. The possible relevance of metallocofactor association is discussed.

## Introduction

Malaria is a prevalent mosquito-borne parasitic disease, heavily affecting developing countries in Africa, Southeast Asia, and Central and South America, causing an estimated 610,000 deaths in 2024^1^. Malaria is caused by the Apicomplexa organisms in genus *Plasmodium*, most commonly by *Plasmodium falciparum,* which is also the deadliest^2^. This disease has been geographically restrained in warm, tropical regions due to *Plasmodium*’s sensitivity to temperature; however, this region of *Plasmodium*’s survivability is predicted to increase as global temperatures are rising^3,4^. Recently, the patient survival rate of malaria greatly increased due to the impact of Artemisinin-based combination therapy^5^. Despite the success, resistance to these combination therapies is beginning to emerge^6^.

The life cycle of *Plasmodium* is complex, starting with transmission from a mosquito vector to a human host during a blood meal^7^. Once *Plasmodium* has invaded the body, it will localize to the liver to replicate and produce merozoites capable of red blood cell invasion until the host liver cells have erupted. Upon release from the liver, merozoites will remain in the blood stream until they successfully invade red blood cells. The invasion of the red blood cell is of interest as it involves an invagination of the host red blood cell plasma membrane, creating a barrier between the heavily toxic environment of the red blood cell and the invading merozoites^5,8,9^. This barrier is referred to as the parasitophorous vacuole (PV) and while it is exceedingly expensive to maintain, its role following infection has remained elusive^10^. The presence of the parasitophorous vacuole is puzzling as its existence appears to complicate simple processes without an obvious purpose. The PV may serve as a protective barrier; however, red blood cells do not have the capabilities to eliminate or detect the parasite. Other erythrocyte-invading pathogens possess a PV during the invasion of a red blood cell but immediately eliminate the PV once the invasion is completed^11–13^. To understand the function(s) of the PV and to potentially identify new antimalarial drug targets, researchers have begun to investigate previously uncharacterized PV-localized proteins. In addition, as the parasite matures it ingests host cell cytosol and digests hemoglobin inside the digestive vacuole (DV). DV is an acidic, lysosome-like organelle^14^. Hemoglobin proteolysis liberates ferriprotoporphyrin IX (Heme). The parasite cannot degrade heme and it is membrane-lytic in its free form. As a measure to protect the parasite from the attack of the liberated heme, most of liberated heme is sequestered within the DV as the insoluble crystal hemozoin^15^. The two compartments, DV and PV, are connected, in that material taken up at the parasite surface must traverse the PV before reaching the site of heme detoxification. A protein that acts on heme could therefore be required in both.

Recently, the PV- and digestive vacuole (DV)-localized essential lipocalin (LCN) was identified^16^. LCN is conserved among all *Plasmodium* species, including *Plasmodium falciparum (Pf)*. A single copy has been identified in the genomes of many apicomplexans^17^. This protein has been identified as a potential target for novel antimalarials, as it is essential for late-stage maturation in erythrocytes with no known homologues in humans. Transcriptional deregulation of LCN caused deformation in hemozoin crystals, alluding to LCN playing a role in hemozoin formation^16^. Moreover, LCN is not confined to the PV but can also be detected in the DV. The protein carries an N-terminal signal peptide that directs it into the secretory pathway. Immunolocalization study places it both at the PV and within the DV of blood-stage parasites^16,17^. Its presence in the compartment where hemoglobin is digested, together with the aberrant hemozoin seen when LCN expression is perturbed, is the strongest circumstantial case that LCN acts on heme itself.

Based on sequence, *Pf*LCN is a putative lipocalin. Lipocalins are a large family of proteins with roles often involving their ability to bind hydrophobic molecules within their canonical eight-stranded antiparallel β-barrel structure^18,19^, but no lipocalins have been characterized in *Plasmodium*^20^ or any other apicomplexans. A 2.4 Å resolution crystal structure was recently solved of *Pf*LCN in space group I2 showing the characteristic lipocalin fold (**Figure S1**)^17^. Small-angle X-ray scattering indicated that *Pf*LCN can form a tetramer in solution, and the contents of the asymmetric unit of the I2 crystal structure suggested that *Pf*LCN oligomerizes with a strong dimeric interface and a weak tetrameric interface (**Figure S1A**)^17^. Unfortunately, in terms of predicting function, no ligand was bound in the observed canonical binding pocket. Given that lipocalins are known to interact with a diverse set of ligands and play a diverse set of roles - such as signal transduction, stress response, and immunological regulation - predicting function from sequence and structure is non-trivial^18–22^.

The PV and its constituent LCN have remained mysterious despite the ongoing flow of information^9^. Here, we solve a second X-ray structure of *PfLCN* in space group C2 demonstrating new crystal packing that is quite remarkable, composed of repeating ring structures. We also examine heme binding using a spectroscopic assay and demonstrate the ability of *Pf*LCN to coordinate a [4Fe-4S] cluster. Regardless, this work provides new insight into *Pf*LCN oligomerization and how access to the putative binding pocket of this lipocalin is gated.

## Results

### High pseudosymmetry, twinning, and translational non-crystallography symmetry complicated the structure determination

Diffraction quality crystals of *Pf*LCN (Molecular weight = 24,155 Da) were grown via sitting drop vapor diffusion experiments with a well solution of 100 mM 4-(2-hydroxyethyl)-1-piperazineethanesulfonic acid (HEPES) (pH = 8.0), 0.15 M MgCl_2_, and 25% (v/v) isopropanol (**Figure S2A**). Despite crystals diffracting up to 2.10 Å resolution, solving the structure was challenging. Initially the diffraction data were indexed and scaled into space group P622 with a unit cell of 109.4 Å, 109.4 Å, 64.3 Å, 90°, 90°, 120°, consistent with the hexagonal morphology of the crystals (**Figure S2B**); we remained unable to phase these data in this space group and unit cell, however. We next considered whether these crystals might have high levels of non-crystallographic symmetry (NCS), thus appearing to have higher-order symmetry than the crystal possessed. After processing these data in lower-order symmetry space groups, we realized the reasons these data had been so difficult to process and phase: first, these crystals have a monoclinic crystal lattice with a β angle close to 90°, thus mimicking an orthorhombic lattice. Furthermore, the crystal lattice displays pseudosymmetry where a 6-fold NCS symmetry axis can be observed, thus resulting in data processing software programs initially predicting a hexagonal crystal lattice. Additionally, such crystal forms are often prone to twinning, and twinning was detected in this dataset (<|*L*|> = 0.37, <*L*^2^> = 0.17) and corrected for in the later stages of refinement. This dataset was finally indexed and scaled in space group C2 with a unit cell of 107.8 Å, 186.9 Å, 64.1 Å, and β = 90.3°, and the structure was phased via molecular replacement. This crystal form displayed high translational NCS (tNCS) and rotational NCS, thus complicating determination of molecules in the asymmetric unit during phasing—these data could only be phased in Phaser-MR by Phenix^23^ when tNCS corrections were not performed. When tNCS corrections were used, the program failed to identify all molecules in the asymmetric unit. The asymmetric unit of our crystal packing is a half ring shape consisting of 6 chains, giving a solvent content of 44.7% (**Figure 1A**). The crystal lattice is comprised of tightly packed repeating rings, consisting of 12 chains each (**Figure 1B-D**).

**Figure 1.**
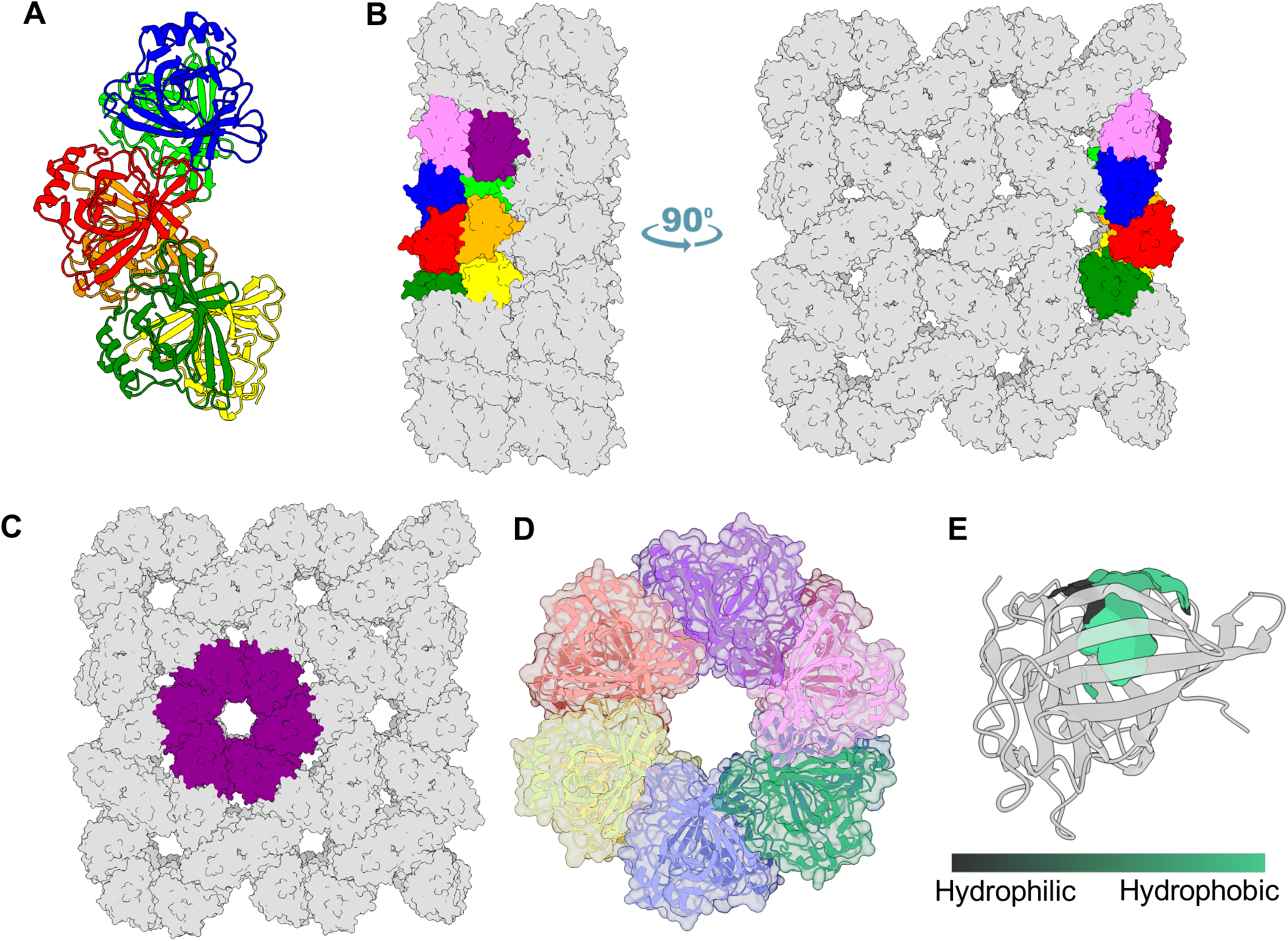
C2 crystal structure of *Pf*LCN. **A.** A ribbon drawing of the asymmetric unit from our C2 crystal structure of *Pf*LCN containing 6 chains. Each chain is colored uniquely (blue, lime, red, orange, green and yellow). **B.** In the crystal lattice, the 6 chains of the asymmetric unit form half of the 12-mer ring-like structures. At the interface of two asymmetric units, the physiological tetramer is observed (blue, lime, violet, and purple chains). **C.** The 12-mer rings pack together to form a densely packed ”wall” with pores. The 12-mer ring shown as a purple surface representation. **D.** The proposed 12-mer ring. Each dimer is colored uniquely. **E.** A ribbon drawing (gray) of a monomer of *Pf*LCN (PDB ID: 6TLB). The putative binding pocket depicted as a surface colored by hydrophobicity (green).

### C2 crystal lattice is formed from repeating 12-mer rings

As mentioned above, *Pf*LCN in solution was observed to form a tetramer as the highest oligomeric state visualized^17^. Thus, it came as a surprise to observe repeating rings in the crystal lattice (**Figure 1B-C**). When analyzing the lattice with respect to hydrophobicity using the Eisenberg scale^24^, the repeating rings become even more striking, with hydrophobic surfaces surrounding the rings (**Figure 2**). Additionally, the faces and centers of the rings are hydrophilic (**Figure 2**). The hydrophobic surfaces do not make such a striking pattern in the crystal packing of the previously published structure, which was reported as having I2 symmetry (**Figure S3A**), compared to our C2 structure (**Figure S3B**).

**Figure 2.**
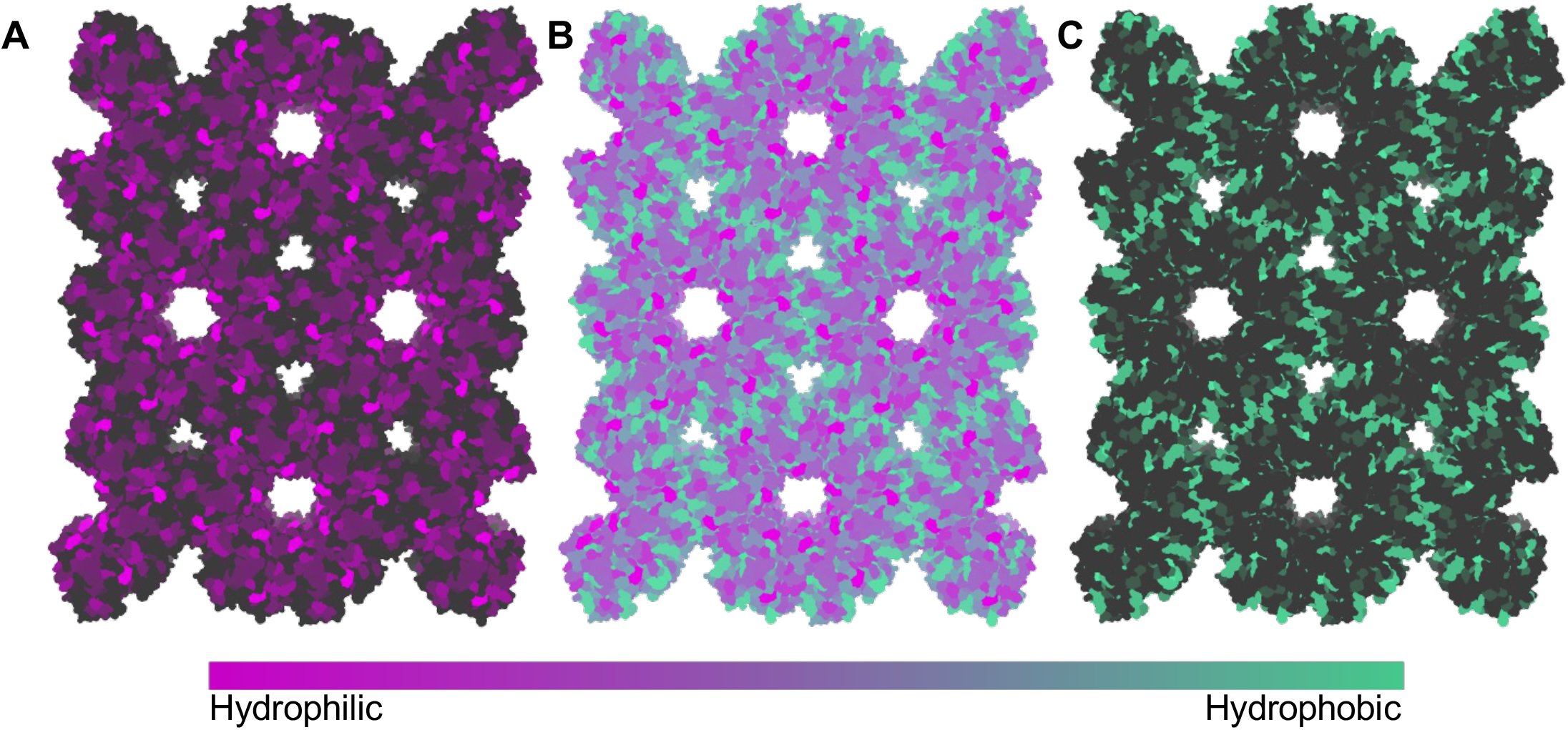
The C2 crystal lattice of *Pf*LCN is formed by repeating 12-mer ring-like structures; the circumference of each ring is hydrophobic. **A.** The C2 crystal lattice with only hydrophilic surfaces colored (magenta). **B.** The C2 crystal lattice with both hydrophobic (green) and hydrophilic (magenta) surfaces colored. **C.** The C2 crystal lattice with only hydrophobic surfaces colored (green).

### Within the crystal lattices of PfLCN, there are two different tetrameric units

In Burda et al. (2020)^17^, the authors propose a tetramer based on the 4 chains observed in their asymmetric unit of their I2 structure (**Figure 3A**). The PDBePISA server^25^ calculates dissociation energies of -16.7 kcal/mol and 1.4 kcal/mol for dimeric and tetrameric interfaces of this proposed tetramer (**Figure 3A**). Notably, a protein interface with a dissociation energy of 1.4 kcal/mol is not stable. We propose a different tetramer from their I2 lattice as the tetramer that has been observed in solution. This tetramer contains the same dimeric unit but a distinct tetrameric interface. For this tetramer, the PDBePISA server^25^ calculates dissociation energies of -19.2 kcal/mol again for the dimeric interface and -16.7 kcal/mol for the new tetrameric interface (**Figure 3B**). The new interface proposed is comprised almost completely of hydrophobic residues (**Figure 3C**). Additionally, this newly proposed tetramer is observed in both I2 and C2 crystal lattices **(Figure S4)**. In the C2 structure, three dimers are in the asymmetric unit with the tetramer forming between protomers that reside in two different asymmetric units. In the previous I2 structure, the tetramer is also generated by crystallographic symmetry.

**Figure 3.**
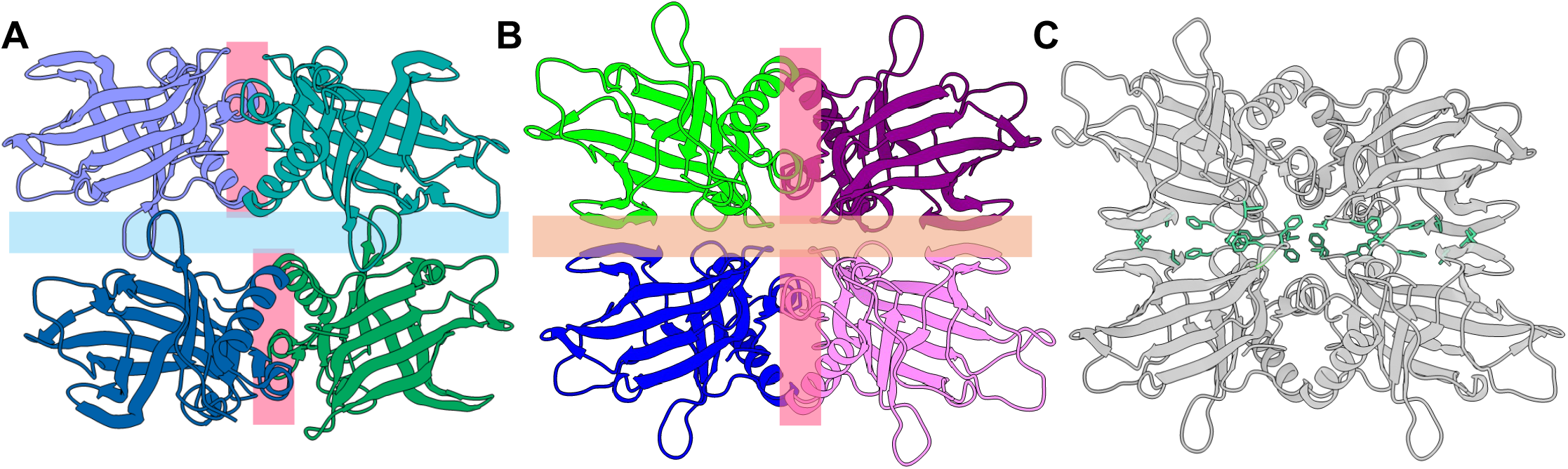
The previously proposed tetramer from the asymmetric unit of the I2 structure compared to the newly proposed tetramer, which is found both in the unit cell of the I2 structure and in our C2 structure. **A.** Ribbon drawing of the published tetramer from the asymmetric unit of the I2 lattice of the reported structure (PDB ID: 6TLB). The protein-protein interface dissociation energies are calculated by the PDBePISA server to be 1.4 kcal/mol (blue line) and -16.7 kcal/mol (red line). **B.** Ribbon drawing of our proposed tetramer shown from the unit cell of the I2 lattice of the reported structure (PDB ID: 6TLB). The protein-protein interface dissociation energies are calculated to be -19.2 kcal/mol (orange) and -16.7 kcal/mol (red line). Each chain in panels A and B is colored uniquely. **C.** A ribbon drawing of the newly proposed tetramer (gray), again from the I2 lattice, with hydrophobic amino acid residues on the new tetramer protein-protein interface depicted as sticks (green).

### The entrance to the putative binding pocket on PfLCN appears gated by a cap region

As expected, monomeric *Pf*LCN looks largely similar between the reported structure and our own (RMSD of all atoms = 0.249 Å)^17^. *Pf*LCN contains a ∼20 amino acid putative signal peptide at the N-terminus which is not present in either structure. Our numbering includes the numbering of the tag, even though it was not present in our construct. The I2 structure does not consider the localization tag in their numbering. Both structures start at the same location, which according to their numbering is residue 11 in one chain and 12 in the other chains, and according to our numbering is residue 33 in one chain or 34 in the other chains. Our *P*fLCN structure matches the prototypical lipocalin fold, consisting mostly of a β-barrel constructed from eight β-strands surrounding a hydrophobic binding pocket (**Figure 4A-B**)^18–20^. The hydrophobic binding pocket was empty in our structure as was the case in the previous I2 structure **(Figure 1E)**. The hydrophobic binding pocket is partially covered in *Pf*LCN by what we will refer to as the “cap region” (residues 58-68). This cap region follows the first β-strand of the lipocalin fold and includes short α-helix followed by a flexible loop (**Figure 4B**). The β-strand that follows the cap region (β-strand 2, residues 68-75), which we refer to as the “pulled β-strand,” is bent in such a way as to allow for the observed cap positioning (**Figure 4A-B**). This positioning of the cap region is anchored by a disulfide bond, which is formed between conserved cysteine residues Cys68 and Cys93 (our numbering). Cys68 is from the bent part of the pulled β-strand and Cys93 is contributed by neighboring β-strand 3 (**Figure 4B**). Although both I2 and C2 structures have the same disulfide bonds, the surface accessibility of this cap region and binding pocket are very different in the newly proposed tetramer (**Figure 4C-D**). In the tetramer proposed by Burda et al. (2020)^17^, the cap region and the binding pocket are completely solvent accessible, allowing a lipocalin to bind a ligand in the binding pocket regardless of oligomeric state (**Figure 4C**). In contrast, our proposed tetramer places the binding pocket and cap region directly on an oligomeric interface, allowing oligomerization to control access of the binding pocket (**Figure 4D**).

**Figure 4.**
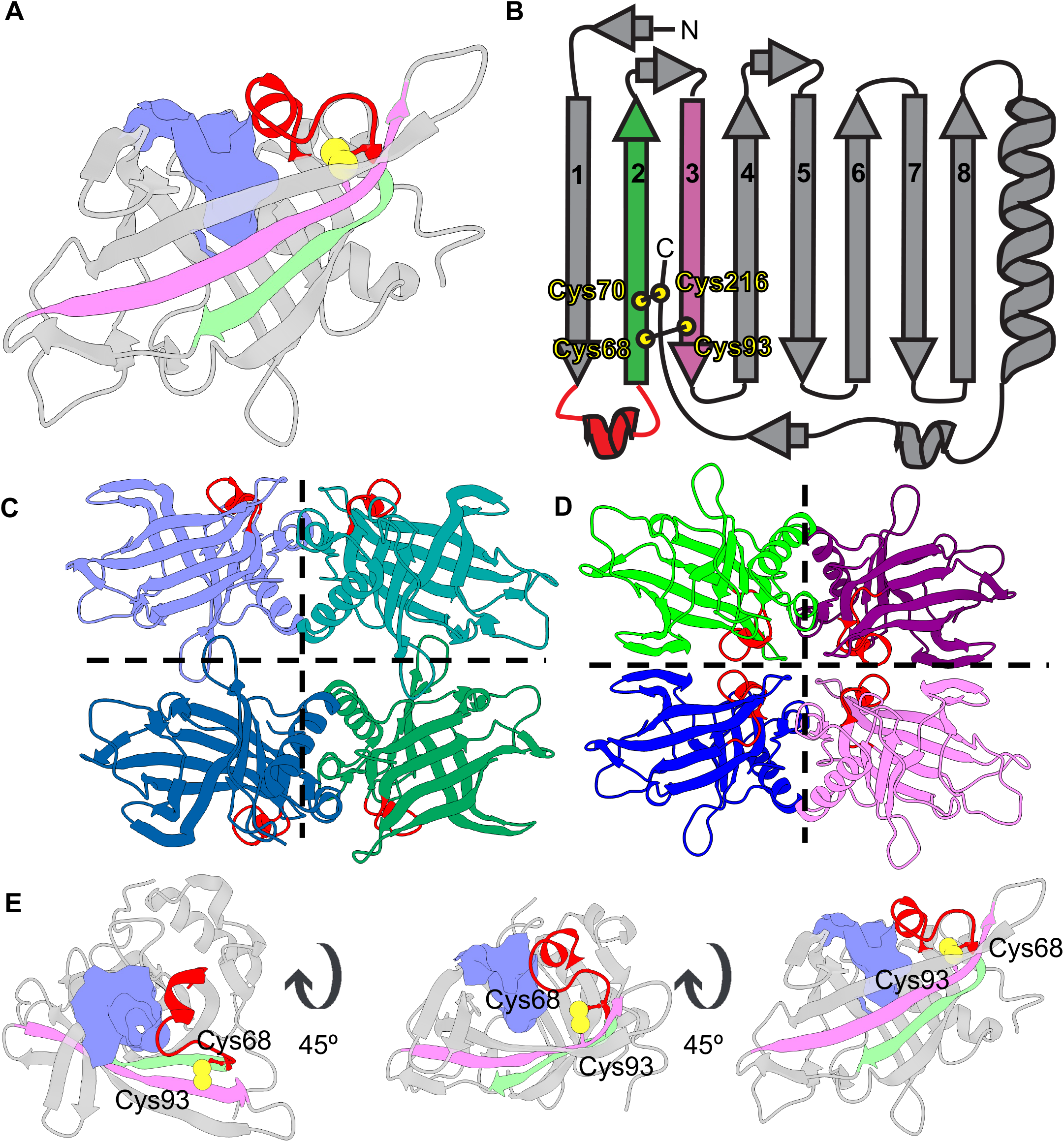
Structure of *Pf*LCN showing proposed binding pocket, a cap region and location of two conserved cysteine residues. **A.** A ribbon drawing of a monomer of *Pf*LCN (gray), highlighting a cap region (residues 58-68, red), which is followed by a β-strand (“pulled β-strand”; residues 68-75, green). The cap region is anchored in place by a disulfide bond (yellow spheres) between Cys68 (from the “pulled” β-strand 2) and Cys93 from β-strand 3 (residues 84-96, violet). The proposed binding pocket is shown as a blue surface. **B.** A topological diagram of *Pf*LCN. Protein regions are colored identically to panel A. The first 21 residues of *Pf*LCN are a localization tag, which is not depicted in a diagram. **C.** A ribbon drawing of the previously reported I2 tetramer showing the cap regions (red) are solvent accessible (PDB ID: 6TLB). **D.** A ribbon drawing of our proposed tetramer showing the cap regions (red) are on a buried oligomeric interface (dashed lines). **E.** With the disulfide anchor, the cap region is positioned to partially cover the putative binding pocket (blue surface).

### Chloride ions may impact the oligomeric state of PfLCN

*Pf*LCN is currently annotated as having three Na^+^ sites in the I2 space group asymmetric unit that is comprised of four chains^17^. However, these Na^+^ sites have B-factors of 20.0 Å^2^, dramatically lower than the surrounding protein environment that ranges from 45.1 to 55.7 Å^2^ according to the CheckMyMetal Metal Binding Site Validation Server^26–29^. Additionally, the Na^+^ ion does not appear to be making any interactions with the protein based on the expected bonding distances for a Na^+^ ion (2.3 – 2.5 Å)^30^. Electron density is also present in our electron density map at the site of those Na^+^ ions on the interface of two chains on one of the tetramer interfaces. Instead of Na^+^ ions, Cl^-^ anions were placed due to more favorable bond distances around 4 Å from neighboring atoms, resulting in six Cl^-^ anions per asymmetric unit with B-factors similar to the surrounding atoms (**Figure 5**)^31^. The crystallizing solution (100 mM HEPES (pH = 8.0), 0.15 M MgCl_2_, 25% (v/v) isopropanol; **Figure S2**) and buffer solution (50 mM HEPES (pH = 8.0), 100 mM NaCl) do not contain many components, leaving limited options to explain the electron density. Thus, we have modeled Cl^-^ anions.

**Figure 5.**
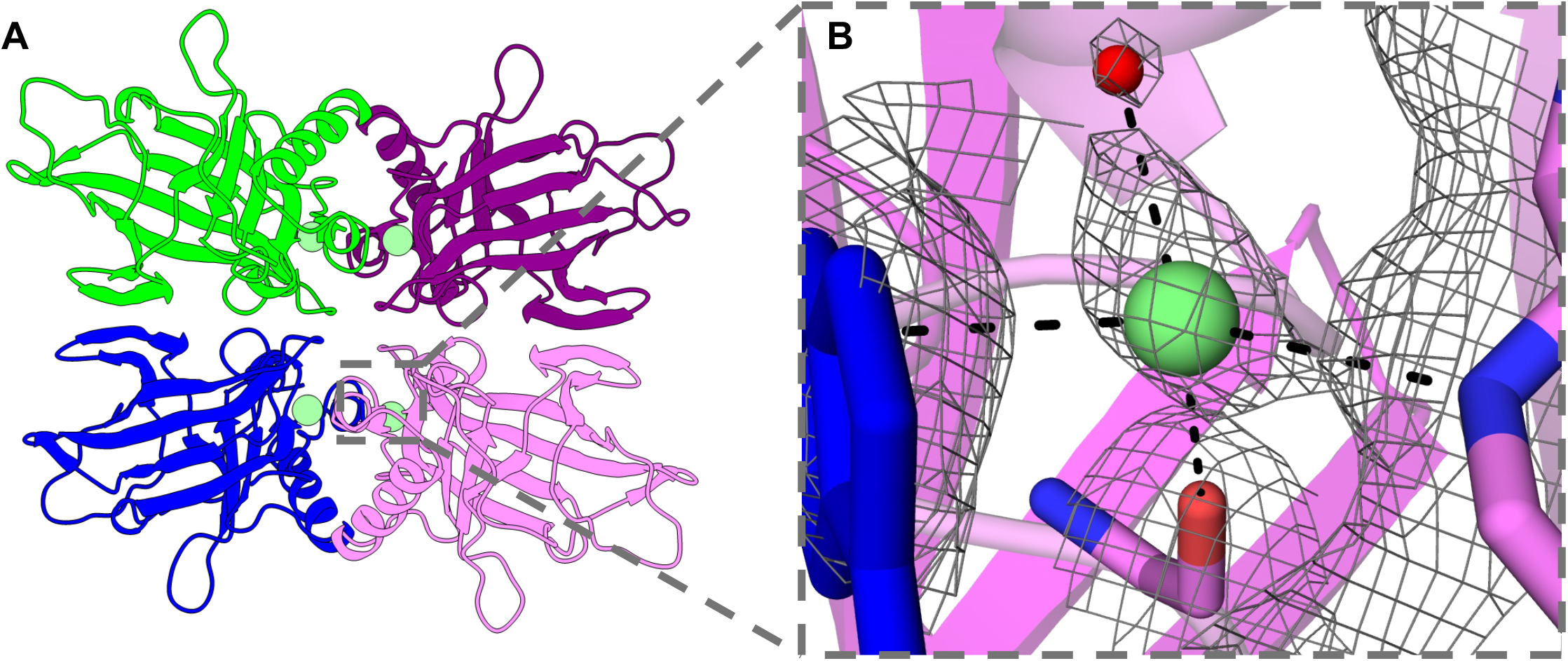
Chloride anions have been modeled in the C2 *Pf*LCN structure in a binding pocket formed at a protein:protein interface. **A.** A ribbon drawing of our proposed tetramer showing the locations of Cl^-^ anions (green spheres) **B.** A magnified perspective of the selected region of panel A with a composite omit map illustrated as a gray mesh. Distances indicated with a dash black line are to atoms within 5 Å. Composite omit map is contoured to 1.0 σ. Water molecule is shown as red sphere.

Given that the crystallization condition contains MgCl_2_, we next investigated whether MgCl_2_ influences the oligomeric state of PfLCN using inline size-exclusion chromatography coupled with small-angle X-ray scattering (SEC-SAXS). In the absence of MgCl_2_, the radius of gyration (*R_g_*) decreases across the elution peak from the value expected for a tetramer (∼30 Å), consistent with dissociation (**Figure S5A**). In contrast, addition of 50 mM MgCl_2_ produces a narrower elution peak and a nearly constant *R_g_* of ∼30 Å, indicative of a stable tetrameric species (**Figure S5B**). Singular value decomposition followed by regularized alternating least squares (REGALS)^32^ analysis revealed that the scattering data are well described by two co-eluting species corresponding predominantly to a tetramer and a minor dimer population (**Figure S5D-E**). The resulting scattering profiles are in good agreement with the tetramer and dimer structures identified in this study (**Figure S5C**), whereas the previously reported tetramer structure (PDB 6TLB) provides a poor fit to the tetrameric scattering profile (**Figure S5F**). Although the possibility of Mg^2+^ promoting tetramerization was explored, the bond distances and surrounding environment are not consistent with the presence of a Mg^2+^ cation. Instead, these further support the presence of a Cl^-^ anion within a tetramer interface.

### PfLCN can bind a [4Fe-4S] cluster using conserved cysteines

Lipocalins are not known to be iron-sulfur cluster-binding proteins, and the discovery that *Pf*LCN can bind a [4Fe-4S] cluster was serendipitous. *Pf*LCN expressed in *E. coli* was found to purify with a brown color that is indicative of an iron-sulfur cluster-containing protein (**Figure S6A**). Prompted by the brown color, we used UV-Vis spectrophotometry to examine the optical properties of the proposed iron sulfur cluster. Consistent with other iron-sulfur cluster-containing proteins, *Pf*LCN exhibits a broad absorbance feature centered at ∼420 nm in addition to a shoulder at 330 nm typical of oxidized [4Fe-4S]^2+^ clusters (**Figure 6A**). Incubation of the sample with excess sodium dithionite led to loss of the brown color in the sample (**Figure S6B**), which correlated with appreciable loss in intensity of both the 330 and 420 nm features and a red shift in the band to ∼427 nm (**Figure 6A**). This behavior is consistent reduction of iron sulfur clusters and less intense S-to-Fe ligand-to-metal charge transfer bands.

**Figure 6.**
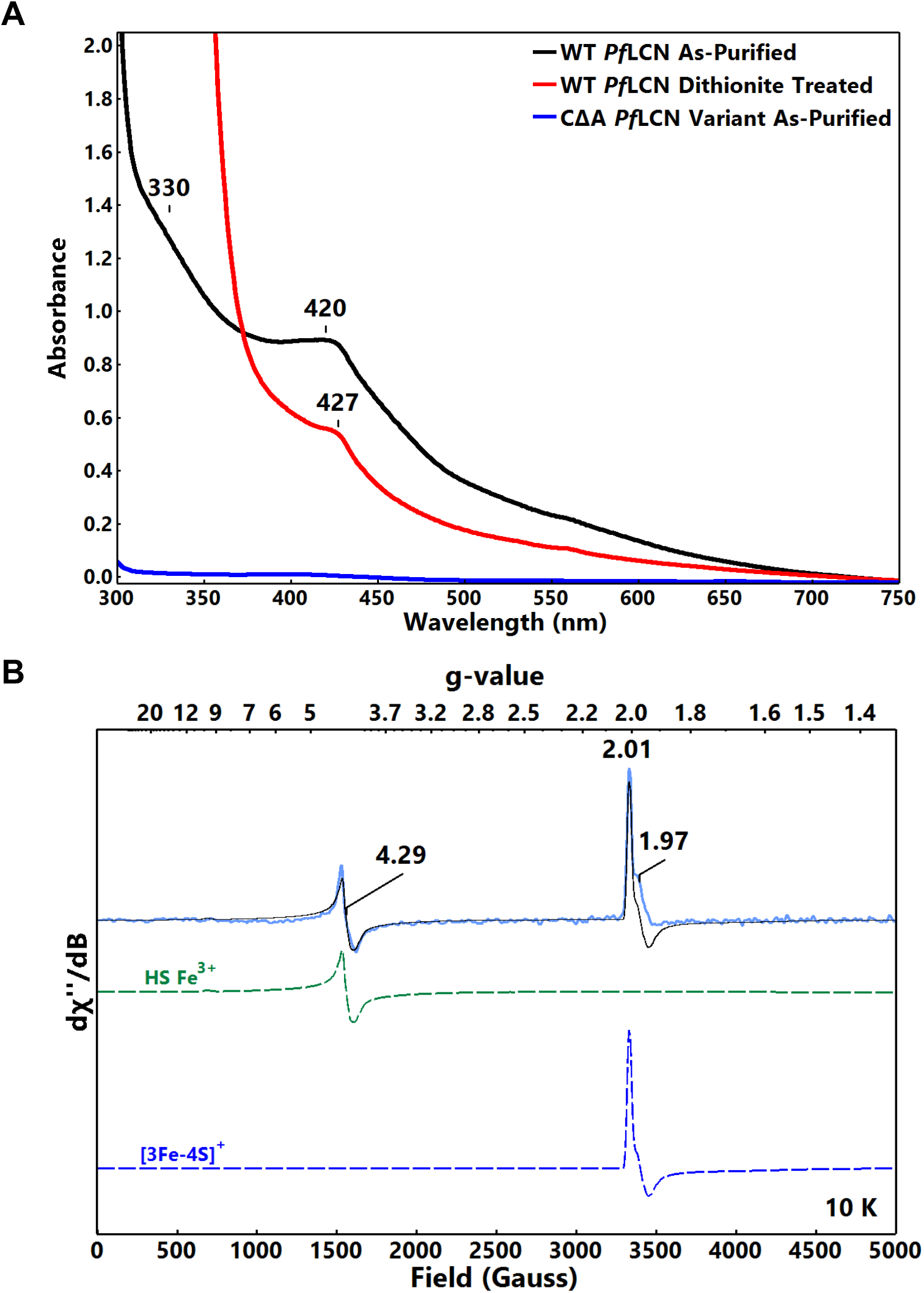
Anaerobically isolated *Pf*LCN exhibits spectroscopic features typical of both high spin Fe^3+^ and reduced [3Fe-4S]^1+^ cluster. **A.** UV-Vis spectrum of 300 µM freshly isolated *Pf*LCN (∼100 µM Fe) (“As-Purified”). After acquiring the UV-Vis spectrum of As-Purified *Pf*LCN (black trace) the protein was spiked with sodium dithionite (7.25 mM final concentration) and incubated for ∼30 min before acquiring another UV-Vis spectrum (“dithionite treated”, red trace). For comparison, a UV-Vis spectrum of the CΔA *Pf*LCN variant was collected (15 µM protein, <2 µM Fe, blue trace) to illustrate how the optical signals arising from protein-bound iron sulfur clusters are abolished by substituting Cys68, Cys70, Cys93, and Cys216 to Ala. **B.** X-band EPR spectra of anaerobically purified 1.3 mM *Pf*LCN (∼0.4 mM Fe) in 10 mM DTT. The light blue trace is experimental data, while the black solid line denotes the net simulation of the data. The dashed green and blue traces are the two sub spectra comprising the net simulation.

We also employed EPR spectroscopy to examine *Pf*LCN both “as-purified” and “fully reduced” to probe the electronic structure of the iron-sulfur clusters within *Pf*LCN (**Table S2)**. Two major resonances were observed within as-purified *Pf*LCN at g ∼ 4.3 and centered at g ∼ 2 (**Figure 6B**). The g ∼ 4.3 feature is typical of fully rhombic (*E*/*D* ∼ 0.333) high spin (HS) (*S* = 5/2) Fe^3+^ at a concentration of 32 µM and is a rather ubiquitous feature within iron-containing metalloenzymes. The higher field signal is axial in nature and is reminiscent of oxidized [3Fe-4S] cluster in the 1+ overall oxidation state (**Table S3)**. We are currently investigating the origin of the [3Fe-4S]^1+^ cluster in *Pf*LCN, which might be due to oxygen-induced decomposition of a [4Fe-4S] cluster during protein purification and/or EPR sample preparation. Simulation of this signal has been complicated as the spectrum approaching the higher field regime is exceedingly broad as is typical of previously reported type 2 [3Fe-4S]^1+^ clusters^33,34^. Indeed, we were unable to obtain a satisfactory simulation when utilizing parameters that are purely axial in nature. As such, a rhombic simulation was employed with a large quantity of *g*-strain in the third g-value to attempt to model the broadened [3Fe-4S]^1+^ spectrum; however, we admit that more comprehensive studies (^57^Fe Mössbauer for example) are needed to probe this feature and constrain its associated simulation parameters (**Figure 6B, Table S4)**. Simulation of the spectrum via this two-site model (high spin Fe^3+^ and [3Fe-4S]^1+^) indicate the presence of both species in our sample, quantified at 32 and 48 µM, respectively.

Addition of sodium dithionite to *Pf*LCN resulted in the formation of multiple new EPR signals (**Figure 7A**). Indeed, a new broad featured centered at *g* ∼ 12 was observed that is indicative of an integer spin system (**Figure 7A**). Based on the *g* value of the feature and several other signals in the higher field regime, discussed below, we have tentatively assigned this signal as *S* = 2 [3Fe-4S]^0^ ^33,35–37^. Additionally, multiple resonances were observed at *g* ∼ 2. Specifically, sharp features at *g* = 2.04, 1.93, and 1.90 were observed, in addition to broad shoulder-like features at *g* ∼ 2.10 and 1.80 (**Figure 7A**). The sharp features fall well in line with previously observed reduced [4Fe-4S]^1+^ (**Table S4)** whereas the broad shoulders near the features have been previously observed in [4Fe-4S]^1+^ that is magnetically interacting with *S* = 2 [3Fe-4S]^0^ ^38,39^. Due to the complexity of the features centered at g ∼ 2, power saturation studies were conducted to further probe the [4Fe-4S]^1+^ species (**Figure S7**). The half-power microwave saturation value (*P*_1/2_) of the sharp features was determined at 10 K to be ∼1.2 mW (**Figure S7**). This value falls well in line with previously published P_1/2_ values for [4Fe-4S]^1+^ species such as the auxiliary cluster of the enzyme PqqE and [4Fe-4S]-containing Fd of *B. stearothermophilus*^40,41^. The complexity of the resonances in the sample has made simulations challenging, however we have been able to fit the spectrum to a three-site model comprised of a high spin (*S* = 5/2) Fe^3+^ species, non-magnetically interacting (S = ½) [4Fe-4S]^1+^, and magnetically interacting (S = ½) [4Fe-4S]^1+^ (**Figure 7A**). Each species was quantified at 4 µM, 8 µM, and 17 µM respectively (**Table S2**), however we have a relatively high degree of uncertainty in the simulation parameters of the magnetically interacting [4Fe-4S]^1+^.

**Figure 7.**
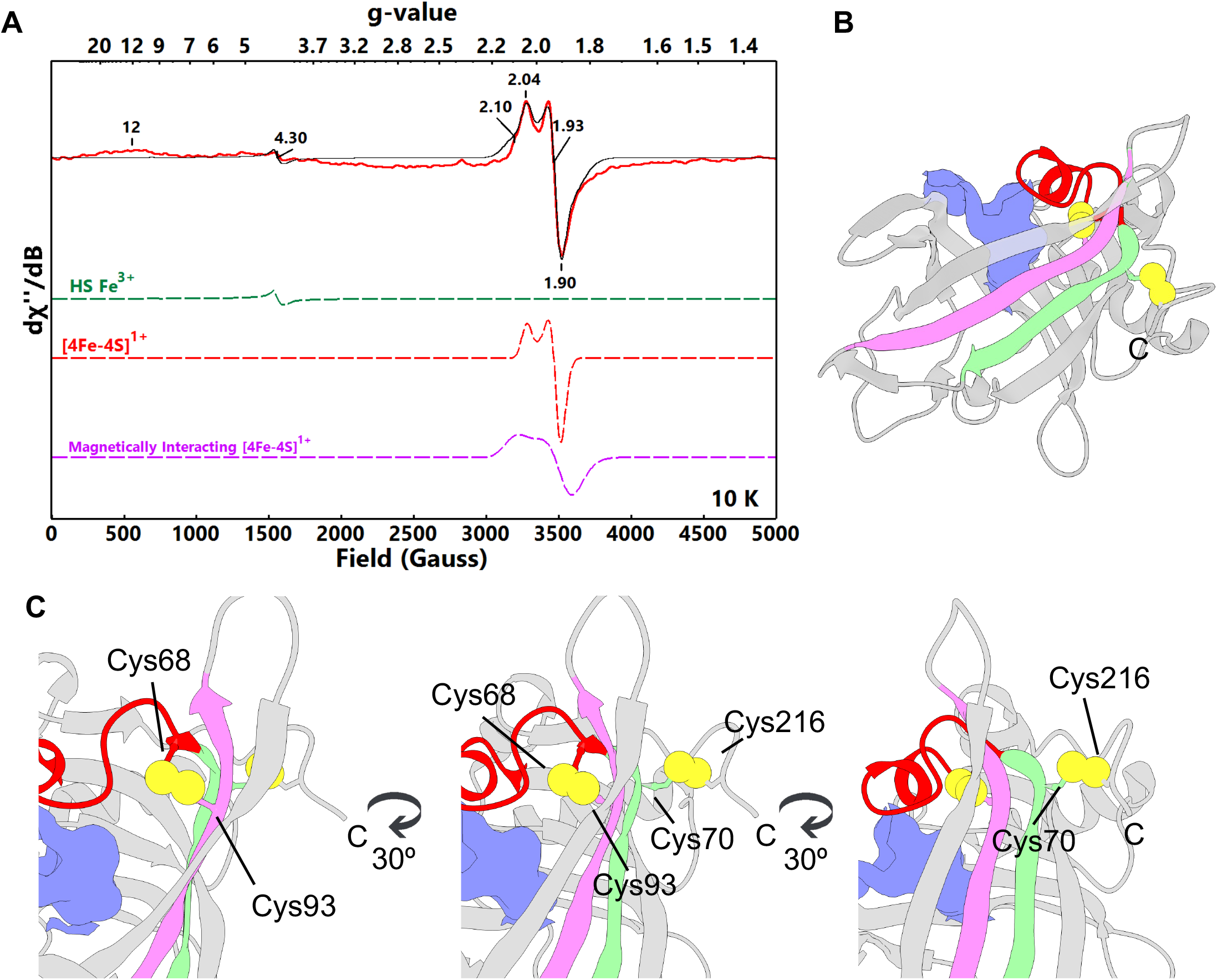
Dithionite treated *Pf*LCN exhibits an integer spin species along with a reduced [4Fe-4S]^1+^ cluster. **A.** X-band EPR spectra of 1.3 mM *Pf*LCN (∼0.4 mM Fe) in 10 mM DTT treated with 10 mM sodium dithionite. The solid red trace is experimental data, while the black solid line denotes the net simulation of the data. The dashed green, red, and purple traces are the three sub spectra comprising the net simulation (see **Table S5** for simulation parameters). **B.** A ribbon drawing of a monomer of *Pf*LCN (gray) showing the four conserved cysteine residues (yellow) are on opposites sides of the pulled β-strand (green) and β-strand 3 (violet) near the cap region (red), inferring that the chelation of a [4Fe-4S] cluster would require a dramatic structural rearrangement. **C.** A magnified depiction of the conserved cysteine residues (yellow) in panel C in three different views as related by arrows with each cysteine residue labeled.

To probe the coordination site of the iron sulfur cluster, all four conserved Cys68, Cys70, Cys93, and Cys216 were substituted with alanine residues, referred to as “CΔA *Pf*LCN”. These mutations resulted in complete bleaching of the previously observed brown color assigned to the iron sulfur cluster from WT *Pf*LCN (**Figure 6A, S6C**). Interestingly, these four cysteine residues are all in the same region of *Pf*LCN but are involved in cysteine disulfide bonds (**Figure 7B-C**). As noted above, Cys68 from the “pulled β-strand” β-strand 2 and Cys93 from β-strand 3 form a disulfide bond. This disulfide is the one that appears to anchor the cap region near the putative hydrophobic binding pocket (**Figure 4E**). Additionally, Cys70, also contributed by the “pulled β-strand,” and Cys216, the second to last residue of the structure, form a disulfide bond. In addition to the fact that the disulfide bonds would need to be reduced for the Cys side chains to bind a [4Fe-4S] cluster, these disulfide bond-forming cysteines are pointing away from each other and are separated from each other by β-strands (**Figure 7B-C**). Cysteines that bind [4Fe-4S] clusters should point toward each other and should have a cavity in between them with space for the cluster. Here, β-strands occupy the space between the cysteines. Therefore, forming a [4Fe-4S] cluster with these four conserved cysteines would require a dramatic conformational change (**Figure 7B-C**). Although dramatic conformational changes are possible, it is also possible that the spectroscopically observed cluster was an intermolecular cluster and not intramolecular. Although intramolecular clusters are more common, intermolecular clusters are known^42^, and Cys70 and Cys216 are surface accessible and thus available for intermolecular interactions. Regardless of whether the spectroscopically observed [4Fe-4S] cluster binds the protein intramolecularly or between protein chains, the presence of a [4Fe-4S] cluster would be expected to alter the cap region and access to the putative ligand binding site and alter the oligomeric state as the cysteine-rich region is near both dimer and tetramer interfaces (**Figure 4D**).

Altogether, the UV-Vis and EPR data are consistent with *Pf*LCN containing an authentic iron sulfur cluster. At this time, we do not know if binding the cluster is physiologically relevant or an artifact of *E. coli* protein expression as there is no *Pf*LCN activity assay or known protein function.

If relevant, however, the structural work indicates that cluster binding likely regulates protein conformation and oligomerization. Given this structural analysis, it is not surprising that obtaining a [4Fe-4S] cluster bound structure in this C2 space group was not possible. This crystallized *Pf*LCN state is not capable of binding a [4Fe-4S] cluster and a dramatic conformational change would be expected to break this tightly packed lattice.

### PfLCN binds heme

As previously mentioned, *Pf*LCN has been connected to hemozoin formation^17^. The location of a heme binding site is not immediately obvious from the structure as the lipocalin binding pocket of *Pf*LCN appears too small to accommodate a heme molecule without a structural rearrangement. Consistent with this observation, an AlphaFold 3^43^ predicted heme-bound structure of *Pf*LCN shows the cap region repositioned away to accommodate the heme in the lipocalin binding pocket (**Figure S8**). Although our structure suggests that movement of the cap region is likely restricted by a disulfide bond between Cys68 and Cys93 (see **Figure 4A-B**), the AlphaFold 3 model shows the disulfide intact despite the large conformational change (**Figure S9A, C, E**). The AlphaFold 3 model is of course just a prediction and this prediction is likely informed by the heme-bound structures of the lipocalins Blc from *E. coli* (**Figure S9B**)^44^ and temperature-induced lipocalin (TIL) from *Arabidopsis thaliana*^45^. *Ec*Blc and *At*TIL bind heme using the lipocalin pocket without any coordinating amino acid residues for the Fe of heme, remaining dependent on the hydrophobic environment of the lipocalin pocket (**Figure S9B**)^44,45^. Though the heme-binding modes are predicted to be similar, the putative cap region of *Ec*Blc (residues 49-57) does not undergo any major conformational change to accommodate the heme (**Figure S9B, D, F**)^44^. There is no experimental structure of apo *At*TIL available to probe conformational changes upon heme binding for *At*TIL.

The predicted model of heme-bound *Pf*LCN was also likely informed by an abundance of structures of nitrophorins, a lipocalin-like family of hemoproteins^46,47^. Nitrophorins have a similar fold as lipocalins with a shared hydrophobic pocket^46,47^. However, nitrophorins notably depend on a proximal His residue in the hydrophobic pocket to coordinate the Fe ion in heme – a feature absent in *Pf*LCN, *Ec*Blc, and *At*TIL^44–47^. The Cys residues that may be responsible for [4Fe-4S] cluster coordination in *Pf*LCN are possible heme ligands but are not conserved in *Ec*Blc or *At*TIL.

To establish if *Pf*LCN binds heme, we utilized UV-Vis spectrometry. We evaluated heme binding under both oxidized and reduced conditions to determine if *Pf*LCN binds heme in either the Fe^2+^ or Fe^3+^ state or both, and whether heme binding requires disulfide reduction. To test for heme binding, *Pf*LCN was expressed in M9-minimal media and purified via affinity chromatography to yield metal free “apo” protein. The resulting apo *Pf*LCN was colorless and exhibited virtually no iron in the protein sample (that is, below the limit of detection of the ferrene assay). Under aerobic conditions, *Pf*LCN was treated with a slight stoichiometric excess of the oxidizing agent K_2_IrCl_6_ to prepare *Pf*LCN with a uniform disulfide formation. Sub stoichiometric quantities of hemin were added to *Pf*LCN and UV-Vis data were acquired (**Figure S10**). A broad absorbance feature was observed at 355 and 387 nm typical of hydroxo-hemin in solution (**Figure S10**). Subsequent titration of hemin into the solution towards a molar excess, relative to *Pf*LCN, did not result in any shifts in the soret band, nor saturation in the absorption band at increasing hemin concentrations (**Figure S10**). These two observations taken together suggest either a lack of heme binding or very poor heme binding under oxidizing conditions.

To probe heme binding properties of *Pf*LCN under reducing conditions, the protein was rendered anoxic and transferred into a glovebox. It was then treated with a slight stochiometric excess of the reductant DTT to fully abolish any disulfide bonds. Following DTT incubation, the sample was treated with a sub stoichiometric amount of hemin in an identical manner previously mentioned. Almost immediately the previously colorless *Pf*LCN turned a pale red color indicative of some degree of heme binding. UV-Vis analysis of this sample conveyed an appreciable bathochromic shift of the soret band to 425 nm with a shoulder at 392 nm in addition to new Q-band features at 560 and 571 nm (**Figure 8**). In parallel another sample of apo *Pf*LCN was prepared under reducing conditions instead using the reductant tris(2-carboxyethyl) phosphine (TCEP). This sample exhibited the same immediate red color change following anaerobic addition of sub stoichiometric hemin quantities and virtually identical UV-Vis signals (**Figure S11**). The later serves as a control that the spectral changes observed in the presence of DTT are due to DTT acting as a reductant and not in some other fashion. Collectively, these experiments show that PfLCN binds heme under reducing conditions but not under oxidizing conditions.

**Figure 8.**
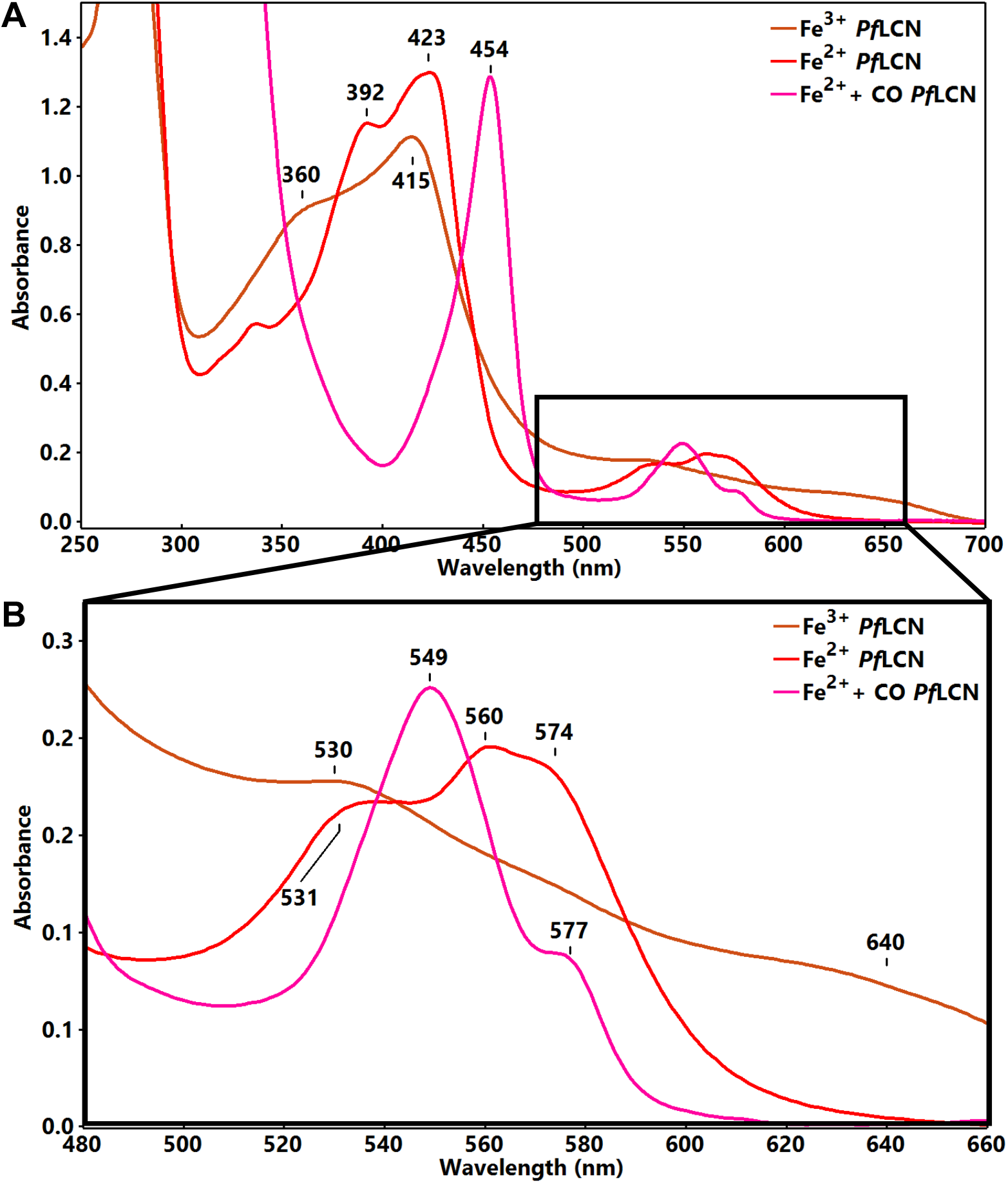
*Pf*LCN binds external hemin and exhibits optical features reminiscent of cytochrome P450. **A.** Representative heme reconstituted spectra of *Pf*LCN in the Fe^3+^, Fe^2+^, and Fe^2+^ + CO states. Samples contained 15 µM *Pf*LCN reconstituted with 0.9 molar equivalents of hemin under anaerobic reducing conditions. The Fe^3+^ sample was generated by removing a reconstituted aliquot from the glovebox which was then chemically oxidized and desalted. The Fe^2+^ and Fe^2+^-CO samples were treated with 30 molar equivalents of sodium dithionite and either directly analyzed or treated with CO prior to analysis. **B.** Magnified Q-bands from panel A.

A quick examination of the extensive heme literature suggests that heme-bound *Pf*LCN exhibits optical features reminiscent of those found in cytochrome P450 enzymes.^48,49^ Specifically, the features correlate nicely with those of five-coordinate Fe^2+^ CYP101, CYP102, P450BioI, and CYP3A4.^50–52^ As an additional probe of the ligation environment, the DTT containing sample was removed from the glovebox, treated with K_2_IrCl_6_, desalted and reconcentrated, prior to optical analysis. This sample elicited a soret band at 415 nm with a shoulder at 360 nm and weak Q bands at 530 nm and 630 nm (**Figure 8**). These bands again fall within the P450 literature and match six-coordinate Fe^3+^.^48,49^

As a final probe of the electronic structure of the heme cofactor, we prepared a sample of *Pf*LCN treated with TCEP, hemin, and sodium dithionite and bubbled CO(g) into the sample. A large soret band shift was observed to 454 nm, matching the hallmark ∼450 nm Fe^2+^-CO species unique to P450 enzymes (**Figure 8**)^48–52^. Subsequent heme titration of *Pf*LCN under anoxic, reducing conditions convey that heme binds the protein at approximately 1:1 stoichiometry with an approximate K_d_ of 13 ± 2 µM (**Figure 9**). All data considered, *Pf*LCN under reducing, anaerobic conditions can bind heme with one of its solvent exposed Cys residues serving as the heme axial ligand as in cytochrome P450. This finding suggests that the AlphaFold 3 model for heme-bound *Pf*LCN shown in **Figure S9A** is lacking as the cysteines are present in disulfides and are too far away to ligate the Fe of the heme. These spectroscopic data do explain our inability to obtain a heme bound crystal structure using our current crystal form. Heme binding must require a conformational change in *Pf*LCN.

**Figure 9.**
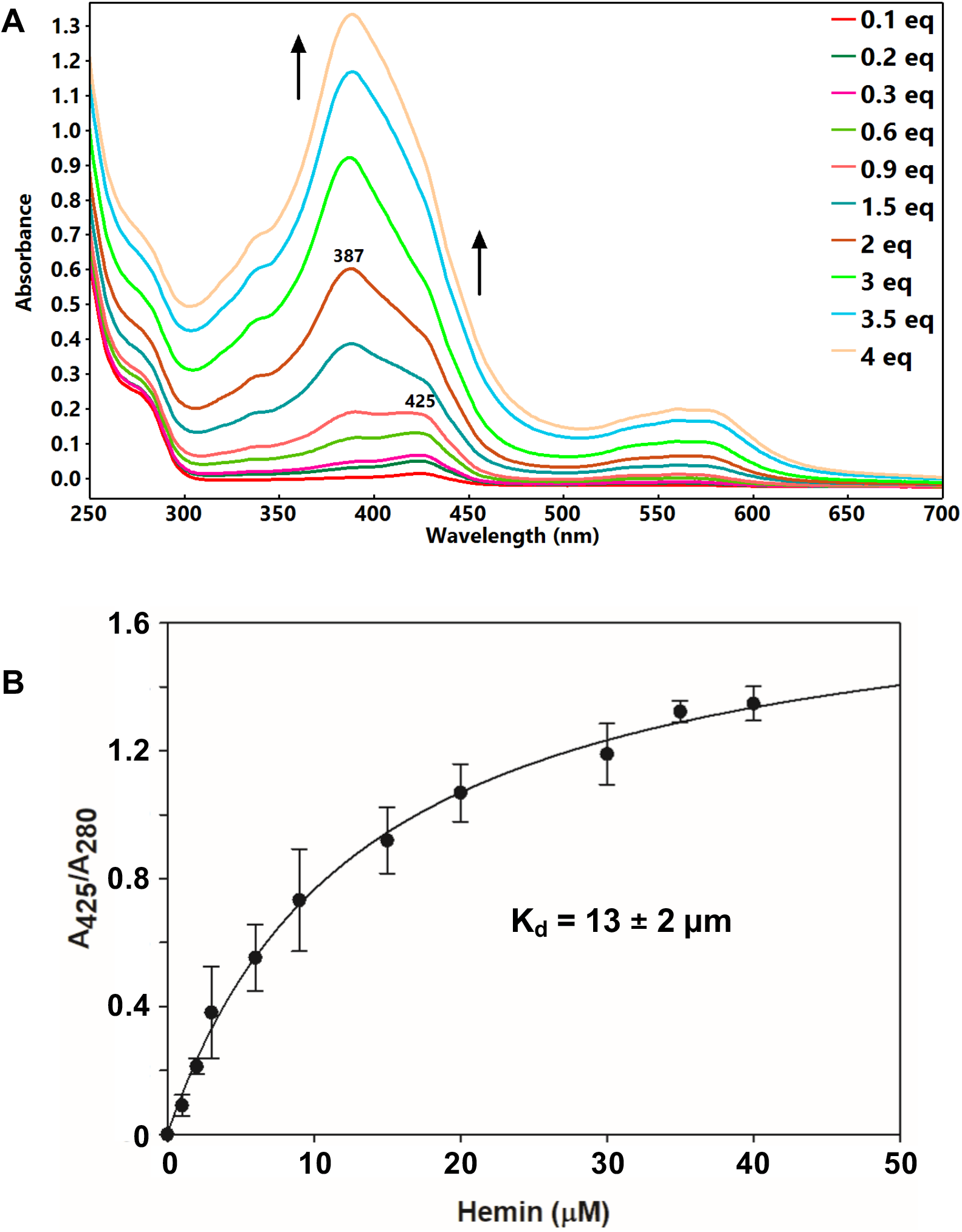
Anaerobically reduced *Pf*LCN binds heme. **A.** Heme titration of reduced *Pf*LCN under anaerobic conditions. Hydroxo hemin was spiked into 10 µM of reduced *Pf*LCN (pretreated with 10 mM DTT for ∼1 hour) in the glovebox. **B.** Normalized *Pf*LCN soret band saturation as a function of hemin concentration. Hemin was titrated into 10 µM of reduced *Pf*LCN and the soret band of the protein:heme complex (A_425_) was recorded and normalized by the protein A_280_ value. Data was collected in triplicate and fit to equation 4 to obtain a dissociation constant for *Pf*LCN hemin binding.

The same heme titration experiments were conducted on the CΔA *Pf*LCN variant to test whether the Cys substitutions had a major effect on heme binding. Consistent with WT *Pf*LCN, little-to-no heme binding was observed under oxidized, aerobic conditions with virtually identical spectra obtained (**Figure S12**). However, heme binding was still observed under reduced, anaerobic conditions with CΔA *Pf*LCN exhibiting identical spectra and comparable heme stoichiometry and affinity (K_d_ ∼ 10 µM) (**Figure S13**). Thus, although a cysteine does appear to ligate heme in *Pf*LCN based on the spectroscopic data shown in **Figure 8**, cysteines are apparently not required for heme binding, at least not under anaerobic conditions where heme is in the Fe^2+^ state. Given that the lipocalin fold provides a binding pocket that can be used to bind heme without direct ligation as discussed above, the ability of CΔA *Pf*LCN variant to bind heme under anaerobic conditions should perhaps not be a surprise.

## Discussion

Emerging drug resistance of *Plasmodium* has increased the priority of identifying and targeting proteins shown to be essential during the symptomatic blood phase of malaria^4^. Though *Pf*LCN has been demonstrated as essential, the function of *Pf*LCN remains enigmatic despite advances from multiple groups^10,16,17^. Both structures of *Pf*LCN show a lipocalin fold with a hydrophobic binding pocket^17^. Though both the structure of *Pf*LCN solved in I2 and our structure solved in C2 are highly similar when comparing individual chains (RMSD = 0.249 Å), incredible differences arise in the crystal packings. The most notable difference is the presence of repeating rings in the C2 lattice (**Figure 1B**), a feature that is not present in the I2 lattice (**Figure S1B**). Additional work is required to determine if the 12-mer ring (**Figure 1D**) is a crystallographic artifact or an observable oligomeric state in solution. The packing in I2 is less dense compared to the packing in C2, with solvent contents of 66.76% and 44.7% respectively^17^. Interestingly, both crystallization conditions contain NaCl and MgCl_2_ and both appear to have an ion binding site. The crystallization conditions differ with the C2 structure requiring 25% isopropanol. We suspect that this alcohol may be necessary to condense *Pf*LCN to form the rings and the more tightly packed lattice.

*Pf*LCN has been shown to integrate into the membranes of the PV despite being soluble and stable in solution without detergent *in vitro*^17^. The structure of *Pf*LCN reveals a protein-protein interface that is hydrophobic and could mediate membrane interactions (**Figure 3C**). Interestingly, the rings of the C2 lattice have hydrophilic faces and a hydrophobic circumference, providing a possibility of the rings being present in a lipid bilayer (**Figure 2**). Further investigation is necessary to determine the oligomeric state of *Pf*LCN when interacting with a lipid bilayer.

The structures of *Pf*LCN show an ion binding site on the interface of two chains, which we modeled as Cl^-^ anions (**Figure 5**). Crystallographic and experimental concentrations of Cl^-^ for *Pf*LCN range between 100-400 mM whereas the Cl^-^ concentration in human plasma is typically between 73-95 mM^53,54^. These high concentrations of Cl^-^ in human plasma make it feasible that this observed chloride-binding site on *Pf*LCN may not just be a crystallographic artifact. Furthermore, a Cl^-^ import mechanism has been proposed as a necessary function in the PV^55^.

Therefore, the Cl^-^ binding site we observed here in the *Pf*LCN structure is worthy of further study. Since Cl^-^ anions are between two chains of *Pf*LCN (**Figure 5**), one might expect that oligomerization is dependent on the concentration of Cl^-^. This idea is supported by SEC-SAXS data that show an increase in tetramerization with increased concentrations of MgCl_2_ (**Figure S5**). Interestingly, the Cl^-^ site is on a different interface than the putative binding pocket, implying that the Cl^-^ concentration may not directly affect access to the binding pocket through oligomerization (**Figure 4D and Figure 5A**).

The spectroscopically observed binding of a [4Fe-4S] cluster by *Pf*LCN remains difficult to explain. Due to the positions of the four Cys residues (Cys68, Cys70, Cys93, and Cys216) being on opposites sides of a β-sheet, it is hard to conceptualize a structural rearrangement that would allow [4Fe-4S] cluster formation (**Figure 7B-C**). Regardless, there is convincing evidence of iron-sulfur cluster coordination by *Pf*LCN (**Figure 6 and Figure 7A**). The crystal packing of both the I2 and C2 crystal lattices prevent obtainment of a structure of a [4Fe-4S] cluster bound state as the structural rearrangements would disrupt the crystal lattices.

Heme binding by *Pf*LCN has been observed spectroscopically (**Figure 8**) and provides a potential direct connection between *Pf*LCN and hemozoin formation^17^, a link that has only been correlative thus far. Though we do not have a heme bound structure, we suspect that heme will bind in the lipocalin binding pocket of *Pf*LCN, ligated by a cysteine. Collectively, our data indicate that heme binding likely requires tetramer disassembly to expose the lipocalin binding pocket and likely require disulfide reduction to facilitate cap region movement, increasing the size of the lipocalin binding pocket to accommodate heme, and to provide a cysteine ligand to the heme. The binding of a [4Fe-4S] cluster would also require reduction of the disulfide bonds, and if the cluster is intramolecularly bound, a conformational change of the protein. It seems unlikely that heme and a [4Fe-4S] cluster can bind to *Pf*LCN at the same time, especially since there are only four cysteines in the protein and cysteine ligation is now implicated in the coordination of both the cluster and the heme. Given the importance of heme and iron to the malarial parasite *Plasmodium falciparum*, our observations that this essential protein can bind heme and can also bind an iron-sulfur cluster, are worthy of future experimentation.

Here, our biophysical and structural studies shed light on possible functions carried out by the essential malarial lipocalin *Pf*LCN and on how a ligand-binding function of *Pf*LCN could be regulated through oligomerization. Further experiments are necessary to understand this fascinating lipocalin with the hopes of leveraging its essentiality to develop anti-malarial interventions.

## Methods

### Expression and purification of 6x-His-PfLCN for X-ray crystallographic structural determination

DNA encoding an N-terminal His-tagged *Pf*LCN (24,155 Da, residues 22-217) with the signal peptide removed (residues 1-21) in a pET-28b(+) vector (gift courtesy of the Laboratory of Professor Jacquin Niles at the Massachusetts Institute of Technology) was transformed into NiCo21 *E. coli* cells (New England Biolabs) in the presence of kanamycin (50 µg/mL) (Sigma-Aldrich). Colonies were used to inoculate 5 mL of LB media (Fisher Scientific) with kanamycin (50 µg/mL) for 16 hr at 37 °C at 220 rpm. 1 L of LB media was inoculated with the 5 mL overnight cultures and allowed to grow at 37 °C at 220 rpm until OD_600_ = 0.6. Upon reaching the desired OD_600_, the cultures were chilled at 4 °C for 1 hr, then induced with 600 µM isopropyl-β-D-thiogalactoside (IPTG) (Sigma-Aldrich) and incubated at 18 °C for 16 hr at 160 rpm. Cells were harvested by centrifugation and frozen to -80°C. Cells from 1L culture were lysed by incubation with 30 mg lysozyme (Sigma-aldrich), 1 tablet of cOmplete protease inhibitor (Roche) and 2 µL Benzonase nuclease (Millipore Sigma) for 3 hr in 25 mL storage buffer (50 mM 4-(2-hydroxyethyl)-1-piperazineethanesulfonic acid (HEPES) (Sigma-Aldrich), 100 mM NaCl (Sigma-Aldrich), pH = 8.0). The lysed cells were spun down at 28,000 xg for 40 min at 4 °C. The supernatant was filtered by 0.22 µm syringe filter (EZFlow) and loaded onto a 5 mL HisTrap HP column (Cytvia) and run at 3 mL/min with storage buffer at 4°C. The supernatant was constantly reapplied to the column over 3 hr. The column was washed with 10 column volumes of wash buffer (storage buffer + 20 mM imidazole (Fisher Scientific)). *Pf*LCN was eluted with 2 column volumes of elution buffer (storage buffer + 200 mM imidazole). *Pf*LCN was purified with Size Exclusion Chromatography (SEC) using a HiLoad 16/60 Superdex 200 gel filtration column (Cytiva) with storage buffer. The 6x-His tag was not removed from 6x-His-*Pf*LCN. 6x-His-*Pf*LCN was collected and concentrated to approximately 10 mg/mL using 10 kDa MWCO Amicon Ultra Centrifugal Filters (Sigma Aldrich). Concentration was determined by UV-Vis absorbance at 280 nm using ℇ_280_ = 19,160 M^-1^ cm^-1^, provided by ProtParam^56^. Protein was stored in 50 mM HEPES (pH = 8.0), 100 mM NaCl at 4 °C.

### Expression and anaerobic purification of FeS cluster loaded Strep-tagged for electronic absorption spectroscopy and Electron Paramagnetic Resonance spectroscopy

For the recombinant expression of FeS cluster incorporated *Pf*LCN a glycerol stock of T7-Express *E. coli*, previously transformed with a pET-28b(+) plasmid encoding N-terminal Strep-tagged *Pf*LCN (gift courtesy of the Laboratory of Professor Jacquin Niles at the Massachusetts Institute of Technology), was used to inoculate 100 mL of LB media supplemented with 50 µg/mL kanamycin and incubated overnight at 30 °C, 150 rpm. The following morning, multiple 1 L LB solutions were inoculated with the overnight starter culture (100x dilution), supplemented with 50 µg/mL kanamycin, and incubated at 37 °C, 200 rpm. Once the flasks reached an OD_600_ of ∼ 0.6, they were removed from the shaker and incubated for ∼30 min at 4 °C. The cool flasks were then treated with ferric citrate and IPTG at final concentrations of 200 µM and 400 µM respectively to induce expression. The cultures were then incubated overnight at 18 °C, 70 rpm to allow for sufficient protein expression. The following day, cells were harvested at 4000 x g, 10 min per spin and stored at -80 °C. Typical experiments yielded 2-3 grams of cell paste per liter of culture.

Anaerobic protein purification of *Pf*LCN was conducted within an MBraun glovebox maintained at 4 °C, O_2_(g) < 0.1 ppm, circulated under a positive N_2_(g) atmosphere. Unless otherwise stated all buffers were either prepared from powders pre-incubated in the glovebox and dissolved in anaerobic water or prepared on the benchtop and gas exchanged via Ar(g) prior to transfer into the glovebox. All plastics were incubated in the glovebox for 2-3 days prior to use. Cell paste was transferred into the glovebox and incubated for ∼15 min to remove trace oxygen introduced during the transfer. The cell paste (∼12 g) was then resuspended in lysis buffer (50 mM HEPES 300 mM NaCl pH = 8.0) supplemented with 10 mM DTT. The slurry was then treated with 30 mg lysozyme (Sigma-Aldrich), 1 tablet of cOmplete protease inhibitor (Roche) and 3 µL Benzonase nuclease (Millipore Sigma) and incubated for ∼20 min. Cells were then lysed by sonication (Qsonica) within the glovebox (10 min total process time, 4 s on, 2 s off, 30% amplitude). The solution was then transferred into multiple centrifuge tubes, sealed, and removed from the glovebox and centrifuged at 28,000 x g for 40 min at 4 °C. After centrifugation the centrifuge tubes were quickly transferred back into the glovebox and incubated for ∼15 min to remove any trace oxygen present. The brown soluble fraction was then applied to a 5 mL Strep-Tactin XT 4Flow column (IBA), pre-equilibrated with lysis buffer, at a 1 mL/min flow rate. The column was then washed with five column volumes of lysis buffer to remove unbound contaminating proteins. *Pf*LCN was eluted from the column by application of two column volumes of lysis buffer supplemented with 50 mM biotin. *Pf*LCN was then buffer exchanged via repeat concentration and dilution in lysis buffer with 10 kDa MWCO Amicon Ultra Centrifugal Filters (Sigma Aldrich) within the glovebox. Following five total dilution cycles, *Pf*LCN was concentrated to ∼10-15 mg/mL, aliquoted, and flash frozen in liquid nitrogen. Protein aliquots were stored at -80 °C prior to subsequent use.

### Expression and aerobic purification of metal-free Strep-tagged PfLCN for heme binding and titrations

DNA encoding a N-terminal Strep-tagged *Pf*LCN (23,949 Da, residues 22-217) with the signal peptide removed (residues 1-21) in a pET-28b(+) vector (gift courtesy of the Laboratory of Professor Jacquin Niles at the Massachusetts Institute of Technology) was transformed into T7 Express *E. coli* cells (New England Biolabs) in the presence of kanamycin (50 µg/mL) (Sigma-Aldrich). Colonies were used to inoculate 5 mL of LB media (Fisher Scientific) with kanamycin (50 µg/mL and allowed to grow at 37 °C at 220 rpm until an OD_600_ = 0.6 to generate glycerol stocks of *Pf*LCN which were flash frozen in liquid nitrogen and stored at -80 °C. For the large-scale expression of apo-*Pf*LCN, a 1 mL glycerol stock was used to inoculate 100 mL of LB supplemented with 50 µg/mL kanamycin and incubated at 30 °C, 150 rpm overnight. At the same time multiple 1 L solutions of minimal media were prepared from sterile M9 salts (Sigma Aldrich) and supplemented with sterile filtered glucose and ammonium chloride as carbon and nitrogen sources. The following morning the 1 L M9 media solutions were inoculated with the overnight starter (100x dilution) and treated with 50 µg/mL kanamycin. *Pf*LCN expression was then conducted in an identical manner outlined above in the *6x-His-PfLCN expression section*.

For protein purification, cells from 1L culture were lysed by incubation with 30 mg lysozyme (Sigma-aldrich), 1 tablet of cOmplete protease inhibitor (Roche) and 2 µL Benzonase nuclease (Millipore Sigma) for 3 hr in 25 mL storage buffer (50 mM HEPES (Sigma-Aldrich)), 100 mM NaCl (Sigma-Aldrich), pH = 8.0). The lysed cells were spun down at 28,000 xg for 40 min at 4 °C. The clarified lysate was filtered with a 0.22 µm sterile syringe filter (EZFlow). The lysate was loaded onto 10 mL of Streptactin-XT Superflow resin (IBA) in a gravity column, which was then washed with 50 mL of storage buffer. Protein was subsequently eluted in three fractions using 6, 16, and 8 mL of elution buffer (storage buffer with 50 mM biotin added). Strep-tagged *Pf*LCN was collected and concentrated to approximately 10 mg/mL using 10 kDa MWCO Amicon Ultra Centrifugal Filters (Sigma Aldrich). Fractions were collected and analyzed by gel electrophoresis. The Strep-tag was not removed from Strep-tagged PfLCN. Concentration was determined by UV-Vis absorbance at 280 nm using ℇ_280_ = 24,660 M^-1^ cm^-1^. Protein was stored in 50 mM HEPES (pH = 8.0), 100 mM NaCl at 4 °C.

DNA encoding an N-terminal Strep-tagged CΔA *Pf*LCN with the signal peptide removed (residues 1-21) in pET-28b(+) vectors (gift courtesy of the Laboratory of Professor Jacquin Niles at the Massachusetts Institute of Technology) was transformed as described above the protein purified in an identical manner.

### Crystallization of PfLCN

Sparse Matrix screens were set up in sitting drop trays using a Phoenix crystallization robot (Art Robbins Instruments) and stored in a Rock Imager 1000 (Formulatrix) at 18° C. To generate diffraction quality crystals used for data processing, 20 mg/mL His-tagged *PfLCN* (24,155 Da) in 50 mM HEPES (pH = 8.0) and 100 mM NaCl was crystallized with 400 µL well solution of 100 mM HEPES (pH = 8.0) (Hampton Research), 0.15 M MgCl_2_ (Hampton Research), 25% (v/v) isopropanol (Hampton Research) in a 2 µL drop at a 1:1 protein:well solution ratio at 18 °C in sitting drops. Crystals typically grew within 1 to 7 days of incubation. Crystals were cryoprotected in ethylene glycol for 5 min, then cryocooled in liquid nitrogen.

### X-ray data collection and processing

X-ray diffraction data were collected at cryogenic temperature (100 K) at the Advanced Photon Source (Argonne, IL) on beamline 24-ID-C using an Eiger 2 X 16 M Detector in a 360° wedge with a 0.25° oscillation and a 0.2 s exposure. All data were indexed, integrated, and scaled in space group C2 at 2.10 Å resolution in XDS^57^ (**Table S1**).

### Structure determination and refinement

The sequence of His-tagged *Pf*LCN was numbered -16-217, with any residue from the N-terminal His-tag contributing residues -16-0. The construct of *Pf*LCN used here has the signal peptide removed (residues 1-21). Initial phases were obtained by molecular replacement using Phaser-MR in Phenix^23^ using Chain A with waters removed from an X-ray crystal structure of *Pf*LCN (PDB ID: 6TLB)^17^ as a search model for 6 chains (44.7% solvent content) in the asymmetric unit at full resolution (TFZ = 52.2, LLG = 6579). Notably, it was important to not account for tNCS corrections during phasing, as this crystal form has various types of NCS which complicated the correction, resulting in no solutions found. A set of R_free_ flags was generated using 5% randomly selected reflections. The initial structure was refined with a rigid body refinement. One round of positional and individual B-factor refinements with six-fold NCS restraints were performed in phenix.refine^23^. Manual model building was done in Coot^58^ against a 2|F_o_|-|F_C_| map contoured to 1.0 σ and a |F_o_|-|F_C_| map contoured to +/-3.0 σ. A composite omit map was generated with 5% of the model omitted systematically using Phenix Composite_omit_map^23^. This omit map was used to validate the model building. The Padilla & Yeates (2003)^59^ L-test carried out by Xtriage in Phenix^23^ determined the presence of twinning. Iterative rounds of refinement using Coot^58^ and Refmac^60^ were completed with NCS restraints removed with the following twin operators and estimated twin fractions applied: h, k, l (0.356), -1/2h+1/2k, 3/2h+1/2k, -l (0.179), -1/2h-1/2k, - 3/2h+1/2k, -l (0.176), 1/2h+1/2k, 3/2h-1/2k, -l (0.094), 1/2h-1/2k, -3/2h-1/2k, -l (0.096), h, -k, -l (0.099). Chloride ions were placed based on bond distances and coordination geometry where clear density was present in both the 2|F_o_|-|F_C_| and |F_o_|-|F_C_| maps contoured to 1.0 σ and 3.0 σ, respectively. Occupancies for chloride sites were determined by matching the B-factor of the chloride atoms to the surrounding amino acid residues and then fixing the B-factors and refining occupancies (**Table S1**). 275 waters were added in density present in the 2|F_o_|-|F_C_| map contoured to 1.0 σ that was 2.5 – 3.5 Å from an atom suited for hydrogen bonding. All chains include residues 34-217 of 217 total amino acid residues with most amino acids unmodelled being localized to the N-terminal including the 6x-His tag. The current R_work_/R_free_ are 0.1631/0.2037 at 2.10 Å resolution (**Table S1**).

### PfLCN FeS cluster electronic absorption spectroscopy

FeS cluster loaded strep-tagged *Pf*LCN was diluted in 50 mM HEPES (pH = 8.0), 300 mM NaCl 10 mM DTT to a final concentration of 300 µM. This sample was then transferred into a septum sealed anaerobic quartz cuvette (12.5 mm width, 12.5 mm length, 10 mm pathlength) and analyzed via UV-Vis. The spectrum resulting from these data were delineated “*Pf*LCN as-purified”. The cuvette was then transferred back into the anaerobic chamber, and the sample was spiked with a small quantity of concentrated sodium dithionite (1.92 M stock solution) to give a final dithionite concentration of 7.25 mM. The cuvette was then resealed and incubated in the glovebox for ∼30 min. Following incubation, the cuvette was removed from the anaerobic chamber and again analyzed via UV-Vis spectrophotometry to generate a spectrum of “*Pf*LCN dithionite-treated”.

### Electron Paramagnetic Resonance Spectroscopy

In an MBraun anaerobic chamber at 4 °C under N_2_ atmosphere, EPR samples containing 250 µL solutions of 1.3 mM FeS cluster loaded strep-tagged *Pf*LCN (∼0.4 mM Fe) in 50 mM HEPES (pH = 8.0), 300 mM NaCl, 10 mM DTT were prepared. EPR samples were either directly transferred to an EPR tube after purification (delineated as *Pf*LCN “as-purified”) or treated with 10 mM sodium dithionite (delineated as *Pf*LCN “fully reduced”) prior to transfer. The samples were then incubated for 30 min prior to freezing under anaerobic conditions in N_2_(l).

EPR spectra were collected using a Bruker EMX-Plus spectrometer equipped with a ER4119HS resonator. Cryogenic measurements were conducted using a Bruker/ColdEdge 4K waveguide cryogen-free cryostat. Sample temperature was regulated with an Oxford Instruments MercuryiTC temperature controller. Unless specifically specified, the following standard parameters were used for each spectrum: 100 kHz modulation frequency, 4 G modulation amplitude, 58 ms conversion time, 9.36 GHz microwave frequency. Each sample was analyzed at microwave powers and temperatures to satisfy non saturating conditions. EPR signal quantifications were accomplished using the software SpinCount developed by Prof. Michael Hendrich at Carnegie Mellon University^61^. During simulations, all intensity factors, both theoretical and experimental, were considered to quantify each signal.

EPR spectra of *Pf*LCN, both as-purified and fully reduced, exhibited trace high spin Fe^3+^ (S = 5/2) often observed in iron containing metalloenzymes. As such, spectra were analyzed with the following S = 5/2 spin Hamiltonian:

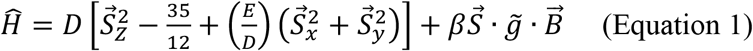

Within equation 1, *D* and *E* correspond to the axial and rhombic zero-field splitting (ZFS) terms. The coordinates (x, y, and z) are the principles axes of the zero-field splitting tensor. The remaining terms have their usual definitions: β is the electron Bohr magneton, *S* is the spin vector, *B* is the magnetic field vector, and *g̃* is the g tensor. The expression of the axial and rhombic ZFS parameters (*E/D*) is characteristic of the electronic environment of the system of study, that is, electronic structures which lie between fully axial (*E/D* = 0) or fully rhombic (*E/D* = 0.333) symmetry.

For quantification of the [3Fe-4S]^1+^ and [4Fe-4S]^1+^ a typical S = ½ spin Hamiltonian was used:

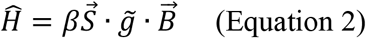

Within equation 2 the terms have the same definitions as outlined above.

To examine the nature of the EPR signals assigned to the *Pf*LCN [4Fe-4S]^1+^ species microwave power saturation studies were conducted. Specifically, the half-power microwave saturation (*P*_1/2_) value was determined by collecting data at increasing microwave powers at a fixed field width and scan rate. The obtained signal area as a function of applied microwave power was fit in SpinCount with the following equation:

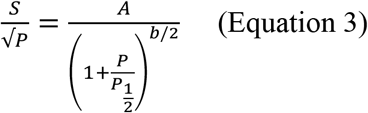

Equation 3 utilizes least-squares fitting of the normalized signal intensity (*S*) as a function of applied microwave power (*P*). The *A*-term is the normalized maximum signal amplitude, while the variable *b* is a spectroscopic inhomogeneity factor characteristic of the spin packet of the detected resonance. Observed signals derived from frozen solutions and powders typically exhibit inhomogeneous line broadening behavior wherein *b* = 1^61–64^.

### Strep-tagged PfLCN heme binding under oxidizing aerobic conditions

An aliquot of metal-free strep-tagged *Pf*LCN, or “apo-*Pf*LCN”, was diluted to 20 µM in 50 mM HEPES (pH = 8.0), 300 mM NaCl on the benchtop. The protein sample was then treated with three molar equivalents of K_2_IrCl_6_ and incubated for ∼1 hr at ambient temperature to fully oxidize the sample. *Pf*LCN was then further diluted in 50 mM HEPES (pH = 8.0), 300 mM NaCl to a final concentration of 10 µM and spiked with increasing molar equivalents of hemin. The stock hemin solution was prepared by dissolving solid hemin powder in aerobic 0.1 M NaOH.

### Strep-tagged PfLCN heme binding under reducing anaerobic conditions

An aliquot of metal-free strep-tagged *Pf*LCN, or “apo-*Pf*LCN”, was first incubated overnight in an MBraun anaerobic chamber at 4 °C under N_2_ atmosphere to render the protein anoxic. The following day, apo-*Pf*LCN was diluted to 20 µM in anoxic 50 mM HEPES (pH = 8.0), 300 mM NaCl and treated either 10 mM DTT or 10 mM TCEP. The protein sample was then incubated for ∼1 hr at ambient temperature to fully reduce the sample. *Pf*LCN was then further diluted in 50 mM HEPES (pH = 8.0), 300 mM NaCl to a final concentration of 15 µM and treated with 0.9 molar equivalents of hemin, prepared by dissolving solid hemin powder in anaerobic 0.1 M NaOH to give a hemin stock solution, to yield so-called “heme-reconstituted-*Pf*LCN”. Heme reconstituted *Pf*LCN samples were further manipulated to generate the following samples:

#### Fe^3+^ Heme *Pf*LCN

A heme reconstituted *Pf*LCN sample was removed from the anaerobic chamber and treated with 3 molar equivalents of K_2_IrCl_6_ for 30 min on ice. The protein was then repeatedly buffer exchanged into 50 mM HEPES (pH = 8.0), 300 mM NaCl to remove the excess oxidant. *Pf*LCN was then diluted once more to a final concentration of 15 µM and analyzed using a Cary 3500 Multicell UV-Vis Spectrophotometer.

#### Fe^2+^ Heme *Pf*LCN

A heme reconstituted *Pf*LCN sample was treated with 30 molar equivalents of sodium dithionite, transferred to a septum sealed anaerobic cuvette, and analyzed via UV-Vis using a Cary 3500 Multicell UV-Vis Spectrophotometer. It should be noted that the addition of sodium dithionite had very little effect on the observed spectrum of *Pf*LCN implying that either DTT or TCEP is sufficient to fully reduce the heme iron.

#### CO-Fe^2+^ Heme PfLCN

Akin to the Fe^2+^ heme *Pf*LCN sample, a heme reconstituted *Pf*LCN sample was treated with 30 molar equivalents of sodium dithionite before transfer to an aluminum crip-sealed glass vial. The vial was then removed from the anaerobic chamber, and the headspace was carefully bubbled with CO(g) for ∼3 min on ice. The sample was then transferred back into the glovebox, placed within a septum sealed anaerobic cuvette, and UV-Vis data was acquired using a Cary 3500 Multicell UV-Vis Spectrophotometer.

### Heme titrations of PfLCN

Metal-free strep-tagged *Pf*LCN was prepared anaerobically by incubation in 50 mM HEPES (pH = 8.0), 300 mM NaCl with 10 mM DTT for 1 hr to render the protein fully reduced. Next 10 mM of anaerobic hydroxo-hemin was prepared by dissolving solid hemin from porcine blood in anaerobic 0.1 M NaOH. Reduced *Pf*LCN was then diluted to a final concentration of 10 µM and transferred to an anaerobic quartz cuvette (12.5 mm width, 12.5 mm length, 10 mm pathlength). Specific quantities (0, 1, 2, 3, 6, 9, 15, 20, 30, 35, and 40 µM) of hemin were spiked into the cuvette and UV-Vis data were acquired at ambient temperature. Samples were typically incubated for ∼1-2 min following hemin addition. Samples were prepared in triplicate.

For fitting the heme titration data, the following equation for single-site ligand binding was employed:

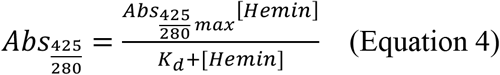

Within equation 4, Abs_425/280max_ is the maximal absorbance of the *Pf*LCN Fe^2+^ soret band normalized to the *Pf*LCN A_280_ band, [hemin] is the final hemin concentration in the cuvette, and K_d_ is the binding affinity of *Pf*LCN for hemin under reduced anaerobic conditions in units of µM.

### Size-exclusion chromatography – Small angle X-ray scattering

SEC-SAXS experiments were performed at the CHESS beamline ID7A at 4 °C using a 250 μm (h) x 200 μm (v) size beam at 9.8 keV with a flux of 3×10¹² photons sec^-1^ mm^-1^ at the sample position. Scattering images were collected on an Eiger 4M detector covering a range of *q* ≈ 0.01-0.55 Å^-1^, where the momentum transfer variable is defined as *q* = 4π/*λ* sin *θ, λ* is the X-ray wavelength, and 2*θ* is the scattering angle. Data integration was performed in BioXTAS RAW^65^. Samples (100 µL of 29.1 mg/mL *Pf*LCN in 50 mM HEPES pH 8.0, 100 mM NaCl buffer with either 0 or 50 mM MgCl_2_) were centrifuged (10,000 × g, 5 min, 4 °C) and loaded onto a Superdex 200 Increase 10/300 column (Cytiva) operated by a GE Akta Purifier at 4 °C that was preequilibrated in a matched buffer. The elution flowed directly into an in-vacuum X-ray sample cell held at 4 °C at 0.3-0.5 mL min^-1^. One to three second exposures were collected throughout elution, integrated scattering profiles were normalized by transmitted intensities, and scattering profiles of the elution buffer were averaged to produce a background-subtracted SEC-SAXS chromatogram.

For each SEC-SAXS dataset, singular value decomposition (SVD) was performed to estimate the number of significant components contributing to the scattering signal. Two significant singular values were identified in both datasets over the elution region shown in **Figure S13**. The dataset collected in the presence of 50 mM MgCl_2_ was further analyzed by evolving factor analysis (EFA)^66^ followed by regularized alternating least squares (REGALS)^32^, as implemented in BioXTAS RAW. EFA was used to estimate the elution ranges of the individual components, and a two-component REGALS model consisting of protein species was subsequently refined. Component 1 was parameterized in real space with *D_max_* = 100 Å and fit over frames 1000-1900 using frames 750-1000 for background subtraction. Component 2 was parameterized using a simple profile representation and fit over frames 600-1110 with frames 423–600 for background subtraction. The resulting component scattering profiles were normalized by the forward scattering intensity, I(0), estimated by Guinier analysis. Structural models were compared with the extracted scattering profiles using CRYSOL^67^ with 20 spherical harmonics.

## ASSOCIATED CONTENT

### Supporting Information

The Supporting Information is available free of charge at XXX.

### Author Contributions

^±^D.M.A., L.R.F.B, and A.M.G.D. contributed equally. D.M.A, A.M.G.D., M.N., K.T.O., J.P.C. and C.L.D designed the experimental plan. K.T.O. carried out recombinant protein expression optimization. D.M.A., A.M.G.D., H.R.G. and J.C.P. isolated proteins. A.M.G.D. crystallized the protein and collected X-ray crystallographic data. L.R.F.B. processed and phased X-ray crystallographic data. D.M.A. built, refined, and interpreted molecular model from X-ray crystallographic data. J.C.P. carried out heme binding assays and spectroscopically characterized the bound iron-sulfur cluster. G.I.J. and N.A. collected and interpreted Size-exclusion chromatography – Small Angle X-ray scattering data. D.M.A, L.R.F.B, K.T.O., J.C.P. and C.L.D. wrote the manuscript.

### Funding

This work was supported by the National Institutes of Health (NIH) Grant R35 GM126982 (to C.L.D) and R35 GM124847 (to N.A.); NIH Biotechnology Training Program T32 GM 008334 (awardee A.M.G.D.); NIH Molecular Biophysics Training Program T32 GM008313 (awardee D.M.A); NSF Graduate Research Fellowship Grant 1122374 (to L.R.F.B) and NSF Graduate Research Fellowship DGE-1650441 (to G.I.J.); by a grant to the Massachusetts Institute of Technology from the Howard Hughes Medical Institute through the James H. Gilliam Fellowships for Advanced Study program (to L.R.F.B, D.M.A., and C.L.D.); and by the MIT UROP office (H.G.). C.L.D. is an HHMI Investigator. The Biophysical Instrumentation Facility for the Study of Complex Macromolecular Systems and the Department of Chemistry Instrumentation Facility at MIT are gratefully acknowledged. This research also used resources of the Advanced Photon Source, a U.S. Department of Energy (DOE) Office of Science User Facility operated for the DOE Office of Science by Argonne National Laboratory under Contract No. DE-AC02-06CH11357. The NE-CAT beamlines (24-ID-C and 24-ID-E) are funded by the National Institute of General Medical Sciences of the National Institutes of Health (NIH, Award No. P30 GM124165). This work is also based on research conducted at the Center for High-Energy X-ray Sciences (CHEXS), which is supported by the National Science Foundation (BIO, ENG and MPS Directorates) under award DMR-2342336, and the Macromolecular Diffraction at CHESS (MacCHESS) facility, which is supported by award 1-P30-GM124166 from the National Institute of General Medical Sciences and the NIH.

### Notes

The authors declare no competing financial interest. Atomic coordinates and structure factors have been deposited in the Protein Data Bank (www.rcsb.org) under the following accession code: 36ZQ.

## SUPPORTING INFORMATION

Supporting information is available free of charge at XXX.

Tables S1-S5: Crystallographic data collection and refinement statistics; EPR species quantifications; Comparative EPR data on [3Fe-4S]^1+^ and [4Fe-4S]^1+^ clusters; Simulation parameters for EPR spectra. Figures S1-S13: A structure of *Pf*LCN reported in space group I2; Protein crystal and diffraction photos; Comparison of packing in crystal lattices; Location of proposed tetrameric unit in C2 and I2 cells; SEC-SAXS data; Photos of protein color; Microwave power saturation EPR data; AlphaFold 3 models for heme-bound *Pf*LCN structure; Example structures of lipocalins; Heme titration under aerobic conditions; Heme binding studies under different reducing conditions; Heme binding data for *Pf*LCN variants in which all four cysteines are substituted with alanines under anaerobic and aerobic conditions.

## ACKNOWLEDGMENTS

We thank Jacquin C. Niles his kind gift of the *Pf*LCN constructs that were used in this study.

