## Supporting Information for "Structural and biophysical characterization of the essential lipocalin LCN in *Plasmodium falciparum*"

[+] Email: jaredp99@mit.edu

[*] Email: cdrennan@mit.edu

**Table S1 Data collection and refinement statistics for *Pf*LCN.**

| | |
| --- | --- |
| **Data collection** | |
| Space group | C2 |
| Cell dimensions | |
| a, b, c (Å) | 107.74, 186.88, 64.08 |
| α, β, ɣ (º) | 90, 90.26, 90 |
| Beamline | APS ID-C |
| Wavelength (Å) | 0.979145 |
| Resolution (Å) | 46.72 – 2.10 (2.23-2.10) |
| $R_{sym}$ or $R_{merge}$ | 0.078 (1.546) |
| I/σI | 13.99 (1.41) |
| $CC_{1/2}$ (%) | 99.9 (66.1) |
| Completeness (%) | 98.1 (97.5) |
| Total Reflections | 622,482 (100,773) |
| Unique Reflections | 72,205 (11,571) |
| Redundancy | 8.6 (8.7) |
| **Refinement** | |
| Resolution (Å) | 46.72 – 2.10 |
| No. reflections | 72,205 |
| No. reflections $R_{free}$ | 3,610 |
| $R_{work}$ / $R_{free}$ | 0.1631/0.2037 |
| No. atoms/molecules | |
| Protein chains per ASU | 6 |
| Protein atoms | 8,990 |
| Protein residues | 1,110 |
| Chloride ions | 6 |
| Waters | 275 |
| *B*-factors ($Å^2$) | |
| Protein chains | 65.0 |
| Chloride atoms | |
| Chloride 1 | 62.32 (Occupancy = 1.00) |
| Chloride 2 | 52.31 (Occupancy = 0.70) |
| Chloride 3 | 56.66 (Occupancy = 0.75) |
| Chloride 4 | 64.07 (Occupancy = 0.80) |
| Chloride 5 | 57.69 (Occupancy = 0.80) |
| Chloride 6 | 56.78 (Occupancy = 0.90) |
| R.m.s. deviations | |
| Bond lengths (Å) | 0.006 |
| Bond angles (º) | 0.2600 |
| Ramachandran plot | |
| Favored (%) | 95.9 |
| Allowed (%) | 4.1 |
| Outliers (%) | 0 |
| Rotamer outliers (%) | 0 |
| Clashscore | 16 |

**Table S2**. ***Pf*LCN EPR species quantifications.**

| *Sample* | *Species* | *Concentration (µM)* |
| --- | --- | --- |
| *Pf*LCN As purified | High Spin $Fe^{3+}$ | 32 |
| | $[3Fe\text{-}4S]^{1+}$ | 48 |
| *Pf*LCN + Excess Dithionite | High Spin $Fe^{3+}$ | 4 |
| | $[4Fe\text{-}4S]^{1+}$ | 8 |
| | Magnetically Interacting $[4Fe\text{-}4S]^{1+}$ | 17 |

**Table S3**. Comparative EPR data on $[3Fe-4S]^{1+}$ clusters.

| *Protein* | *g-values* | *Reference* |
| --- | --- | --- |
| *P. falciparum* LCN | 2.01, 1.97 | This work |
| *D. africanus* Fd1 | 2.01, 1.97 | [1] |
| *D. vulgaris* Qrc | ~2.01 | [2] |
| *E. coli* PFL-AE | ~2.01 | [3] |
| *T. Thermophilus* Fd | 2.02, ~1.97 | [4] |
| *E. coli* Fumerase A | 2.02, 2 | [5] |
| *S. acidocaldarius* Fd | 2.02 | [6] |
| *D gigas* Fd2 | 2.02, 2.0, 1.97 | [7] |
| *A. Vinelandii* Fd1 | 2.07, 2.014, 1.99 | [8] |
| *L. lactis* RNR | 2.033, 2.015, 2.004 | [9] |

**Table S4**. Comparative EPR data on $[4Fe\text{-}4S]^{1+}$ clusters.

| *Protein* | *g-values* | *Reference* |
| --- | --- | --- |
| *P. falciparum* LCN | 2.04, 1.93, 1.89 | This work |
| *M. extorquens* PqqE | 2.040, 1.927, 1.897 | [10] |
| *B. stearothermophilus* Fd | 2.04, 1.94, 1.90 | [11] |
| *E. coli* Fumarase A | 2.03, 1.94, 1.88 | [5] |
| *E. coli* RNR | 2.02, 1.92, 1.88 | [12] |
| *E. coli* PFL-AE | 2.01, 1.94 | [13] |
| *R. capsulatus* Fd1 | 2.10, 2.02, 1.95, 1.83 | [14] |
| *D. vulgaris* Qrc | 2.07, 2.01, 1.97, 1.93, 1.91, 1.88 | [2] |

**Table S5**. **Simulation parameters for the *Pf*LCN EPR spectra.** For the simulation of the various paramagnetic species within the *Pf*LCN samples, the following constraints were employed: The ZFS parameter $D$ of the $Fe^{3+}$ species was fixed at 1 $cm^{-1}$ based on the literature precedent of previously characterized $Fe^{3+}$ species. The linewidth of the $Fe^{3+}$ species was fixed at 7 Gauss, while the two reduced $[4Fe-4S]^{1+}$ clusters and oxidized $[3Fe-4S]^{1+}$ cluster signals all had a fixed linewidth of 3 Gauss. One σ is defined as one standard deviation for a Gaussian line shape regarding the specific parameter specified.

| ***Species*** | ***Spin State (S)*** | $g_x,g_y,g_z$ | $\sigma_{gx,y,z}$ | ***E/D*** | $\sigma_{E/D}$ |
| --- | --- | --- | --- | --- | --- |
| High Spin $Fe^{3+}$ | 5/2 | 1.98, 2.016, 2.019 | - | 0.32 | 0.256 |
| *$[3Fe-4S]^{1+}$ | ½ | 1.85, 1.93, 2.01 | 0.06, 0.034, 0.007 | - | - |
| $[4Fe-4S]^{1+}$ | ½ | 1.89, 1.93, 2.04 | 0.022 | - | - |
| **Magnetically Interacting $[4Fe-4S]^{1+}$ | ½ | 1.84, 1.92, 2.1 | 0.049 | - | - |

*As we were only able to detect resonances associated with the $[3Fe-4]^{1+}$ at 2.01 and 1.97 we have tentatively assigned the shoulder at g ~ 1.85 as the third g value, but with a large degree of g-strain typical of type 2 $[3Fe-4S]^{1+}$ clusters.

**Many of the simulation parameters of the $[4Fe-4]^{1+}$ magnetically interacting with the integer spin species observed at $g$ ~ 12 have large degrees of uncertainty due to the broad nature of the signal and relatively low spin quantification.

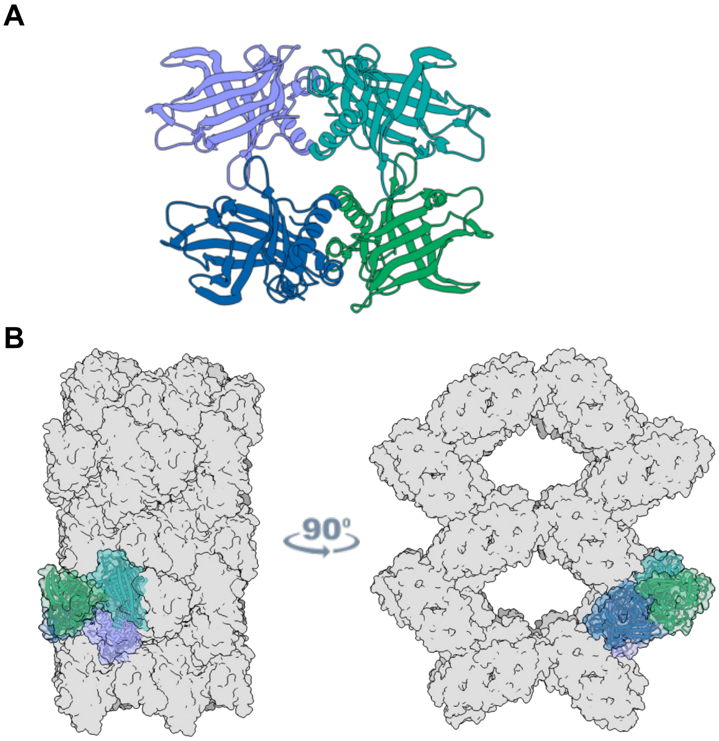

**Figure S1. A structure of *Pf*LCN has been reported in space group I2. A.** A ribbon drawing of the asymmetric unit and proposed biological tetramer from the crystal structure of *Pf*LCN (PDB ID: 6TLB) containing 4 chains. Each chain is colored uniquely. **B.** The crystal lattice from the space group I2 crystal structure of *Pf*LCN (PDB ID: 6TLB). The asymmetric unit is shown as a colored region.

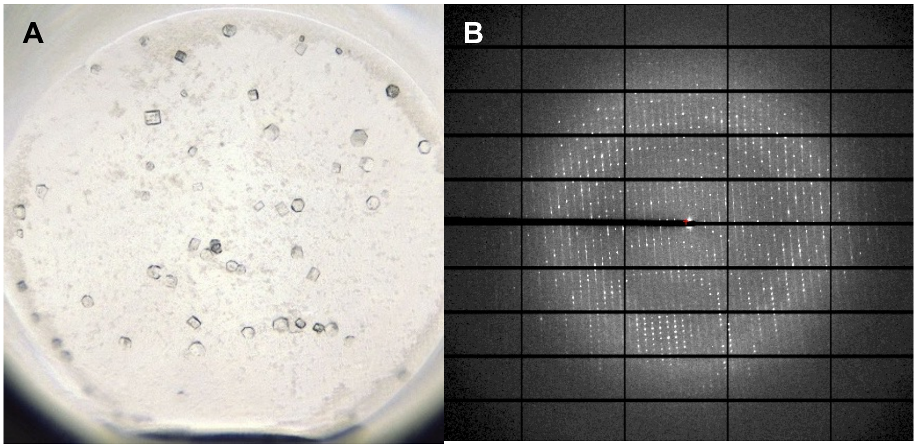

**Figure S2. C2 crystals of *P*fLCN diffracted to 2.4 Å resolution. A.** An image of diffraction quality crystals of *Pf*LCN. The pictured crystals were grown in a well solution of 100 mM HEPES (pH = 8.0), 0.15 M $MgCl_2$, 25% (v/v) isopropanol. **B.** A selected frame of the X-ray diffraction from crystals of *P*fLCN.

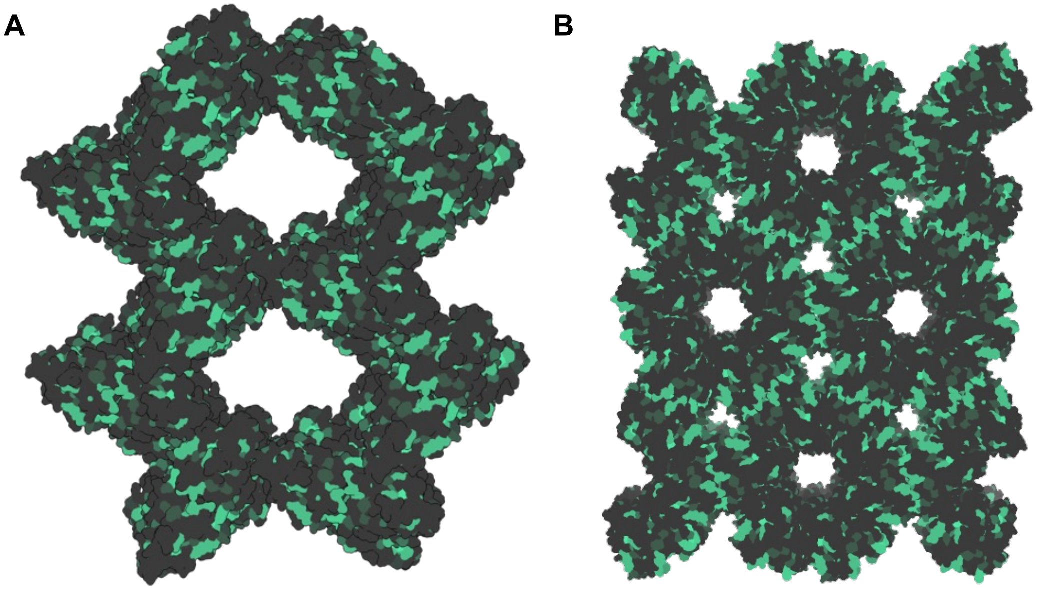

**Figure S3. The crystal lattices of the two crystal structures of *Pf*LCN show dramatic differences with respect to patterns of hydrophobicity**. **A.** The I2 crystal lattice of the reported *Pf*LCN structure (PDB ID: 6TLB) with only hydrophobic surfaces colored (green). **B.** The C2 crystal lattice of our structure of *Pf*LCN with only hydrophobic surfaces colored.

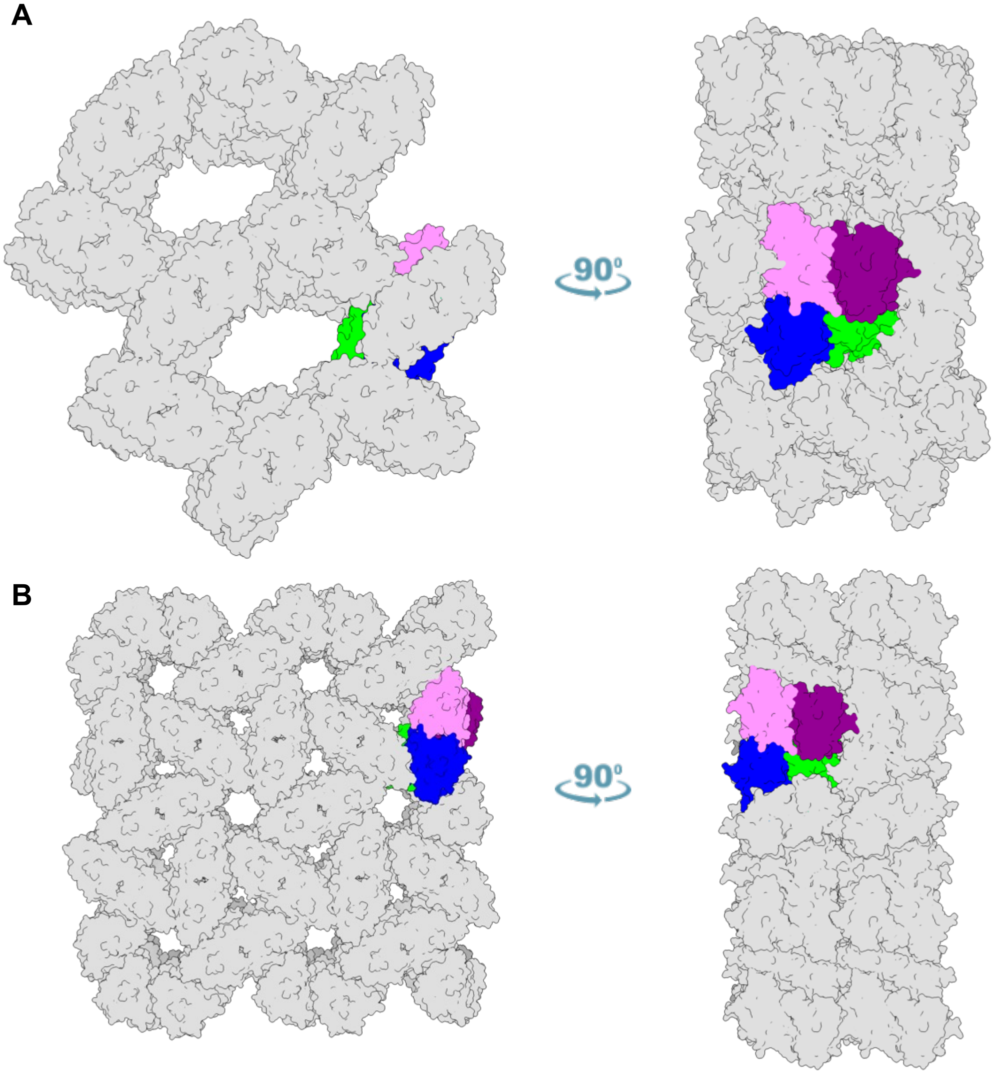

**Figure S4. The new proposed tetrameric unit is present in both crystal lattices of *Pf*LCN**. **A.** A surface representation of the crystal lattice from the reported I2 crystal structure of *Pf*LCN. Each chain of the proposed tetramer is numbered on the right: chain 1 is pink, chain 2 is blue, chain 3 is purple, and chain 4 is green. **B.** A surface representation of the C2 crystal lattice from our crystal structure of *Pf*LCN with coloring as in A.

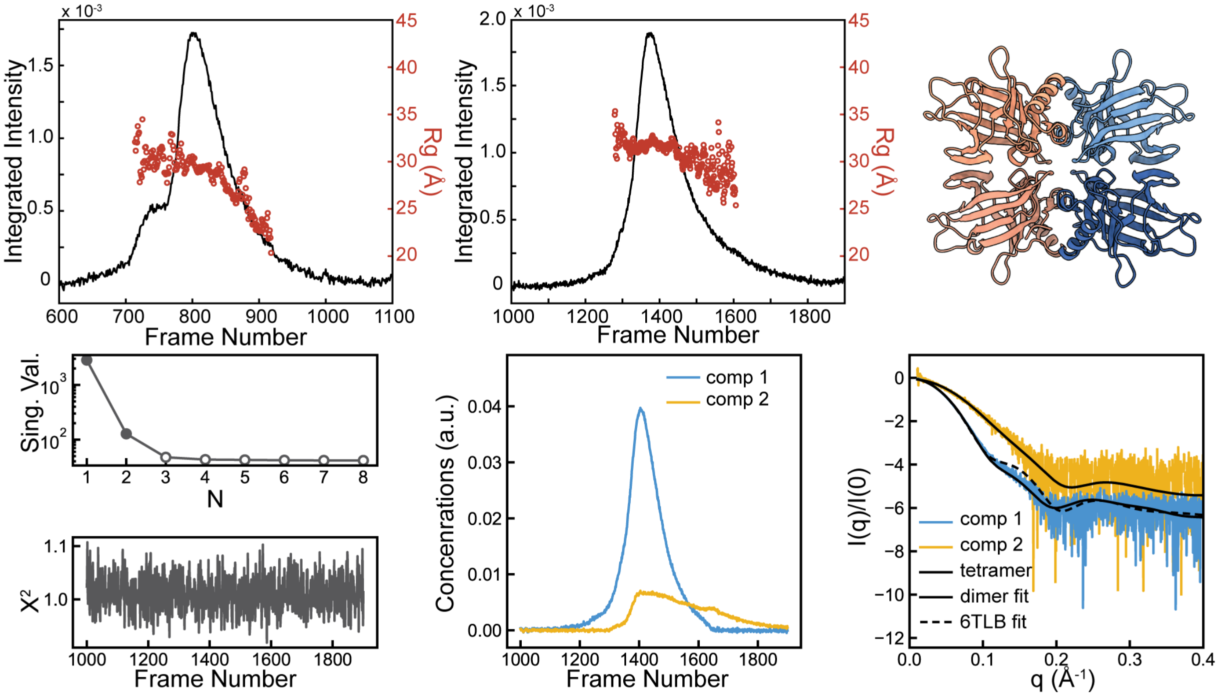

**Figure S5. Addition of 50 mM $MgCl_2$ promotes tetramer formation in *Pf*LCN. A.** SEC-SAXS trace of *Pf*LCN in 50 mM HEPES (pH 8.0) and 100 mM NaCl. Two overlapping peaks are observed, and the radius of gyration ($R_g$) decreases substantially across the elution profile, indicating dissociation of the oligomeric species. **B.** SEC-SAXS trace of *Pf*LCN in 50 mM HEPES (pH 8.0), 100 mM NaCl, and 50 mM $MgCl_2$. In the presence of $MgCl_2$, the $R_g$ remains relatively constant near 30 Å, consistent with a stable tetramer. **C.** The tetramer identified in this work adopts a dimer-of-dimers architecture composed of two dimers (salmon and blue). **D.** Singular value decomposition of the SEC-SAXS data in panel B reveals two significant singular values (top). REGALS analysis using two protein components yields a satisfactory model (bottom). **E.** Concentration profiles of the two components obtained from REGALS[15] analysis. **F.** Normalized scattering profiles corresponding to the two species shown in panel E. Component 1 (blue) agrees well with the tetramer identified in this study (panel C), whereas component 2 (salmon) is consistent with the dimer species represented by either the salmon or blue dimer in panel C. Comparison with the previously reported tetramer structure (PDB: 6TLB) shows that this model provides a poor fit to component 1.

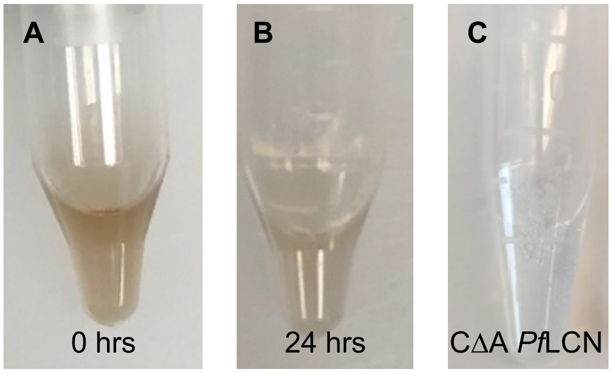

**Figure S6. *Pf*LCN purifies with a brown hue that degrades over time. A.** *Pf*LCN imaged immediately after size-exclusion and concentration. **B.** *Pf*LCN imaged 24 hrs after size-exclusion and concentration. **C.** CΔA *Pf*LCN imaged immediately after affinity chromatography and concentration.

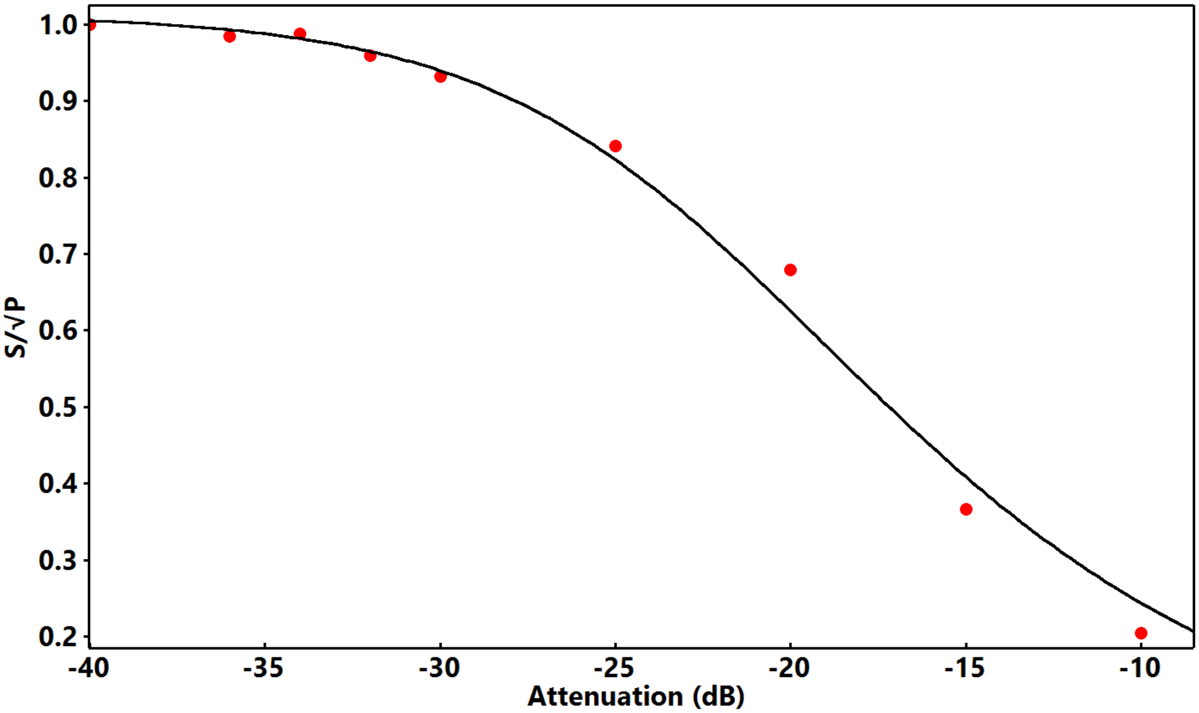

**Figure S7. The resonances at *g* ~ 2 of *Pf*LCN exhibit a $P_{1/2}$ consistent with $[4Fe-4S]^{1+}$.** Microwave power saturation data for the observed *Pf*LCN $[4Fe-4S]^{1+}$ (non-magnetically interacting) obtained at 10 K as fit by equation 3 to obtain a $P_{1/2}$ of ~1.2 mW.

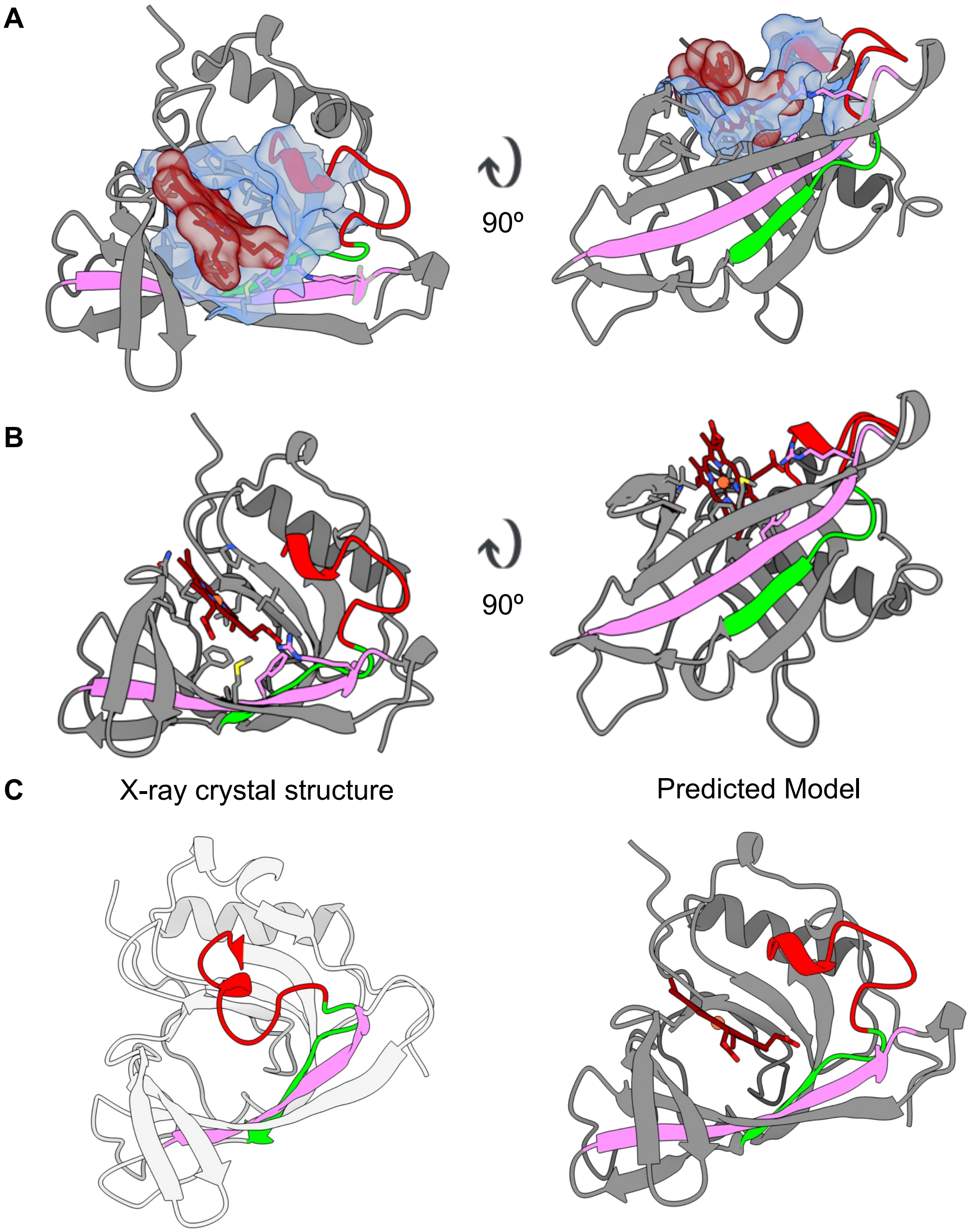

**Figure S8. AlphaFold 3 predicted heme-bound *Pf*LCN structure differs from X-ray crystal structure in positioning of cap region. A.** A ribbon depiction of AlphaFold 3[16] predicted heme-bound *Pf*LCN (gray) with heme (dark red) in the lipocalin binding pocket surface (blue). The pulled β-strand (green), β-strand 3 (violet), and the cap region (red) are highlighted. Amino acid residues within 4 Å of heme are depicted as sticks. The cysteines of the disulfides are not within 4 Å. **B.** Same structure and same coloring as in A but without surfaces. **C.** C2 crystal structure of *Pf*LCN (left) compared to AlphaFold 3 model of heme-bound *Pf*LCN (right). Same coloring as in A.

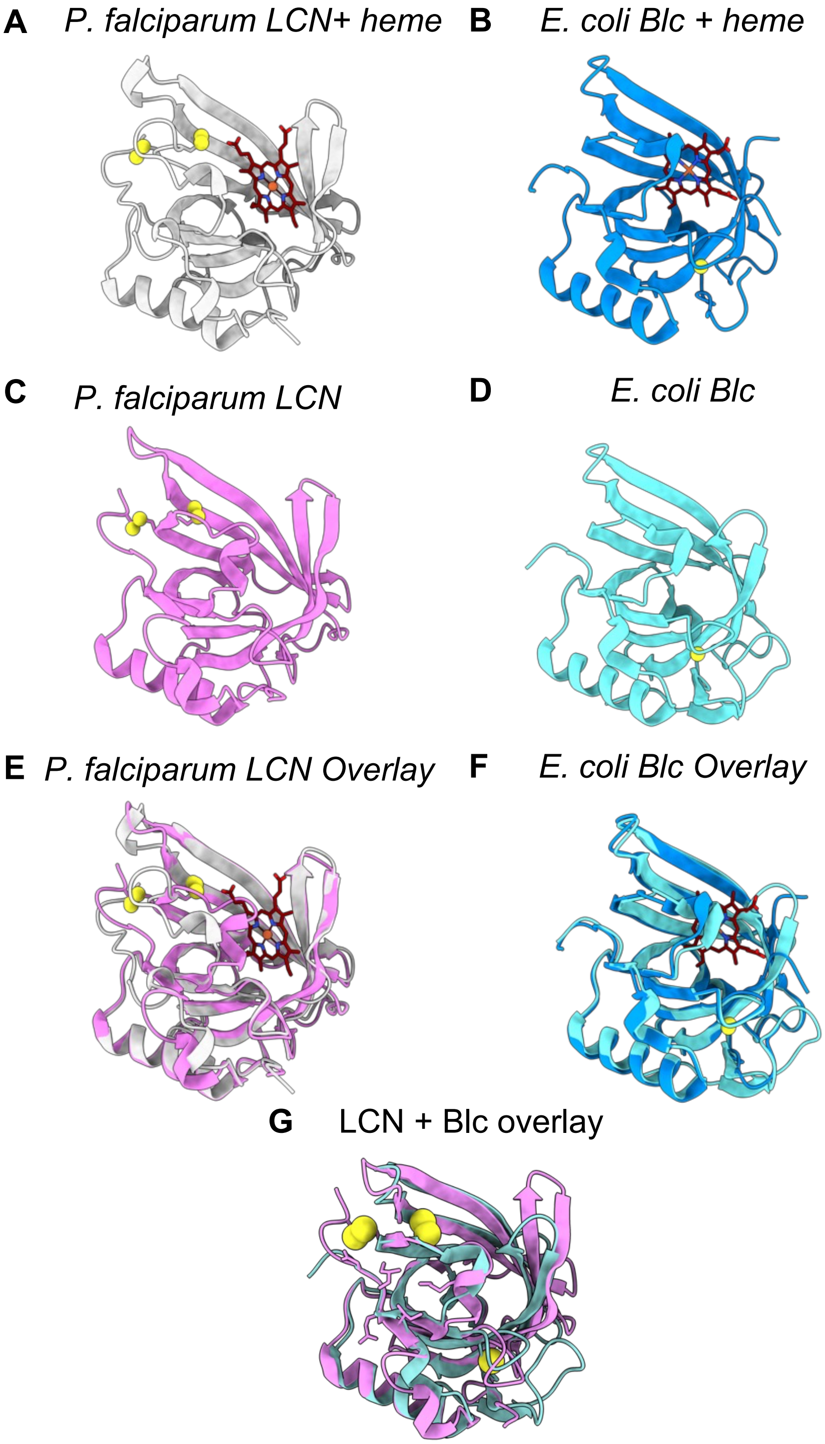

**Figure S9. Structures of *Ec*Blc, a lipocalin with high sequence similarity to *Pf*LCN, have been solved with heme bound.** All panels include the sulfur atoms of all cysteines depicted as yellow spheres. **A.** A ribbon depiction of an AlphaFold 3[16] prediction of *Pf*LCN (gray) with heme bound (dark red). **B.** A ribbon depiction of *Ec*Blc (blue) (41.5% sequence similarity) with heme bound (PDB ID: 6VRI). **C.** A ribbon depiction of *Pf*LCN (this work, pink). **D.** A ribbon depiction of *Ec*Blc (cyan). **E.** A ribbon depiction overlay of *Pf*LCN (pink) with an AlphaFold 3[16] prediction of heme bound *Pf*LCN (gray). **F.** A ribbon depiction overlay of *Ec*Blc (cyan) (PDB ID: 1QWD) with heme-bound *Ec*Blc (blue) (PDB ID: 6VRI). **G.** An overlay of *Pf*LCN and *Ec*Blc (RMSD = 0.902 Å).

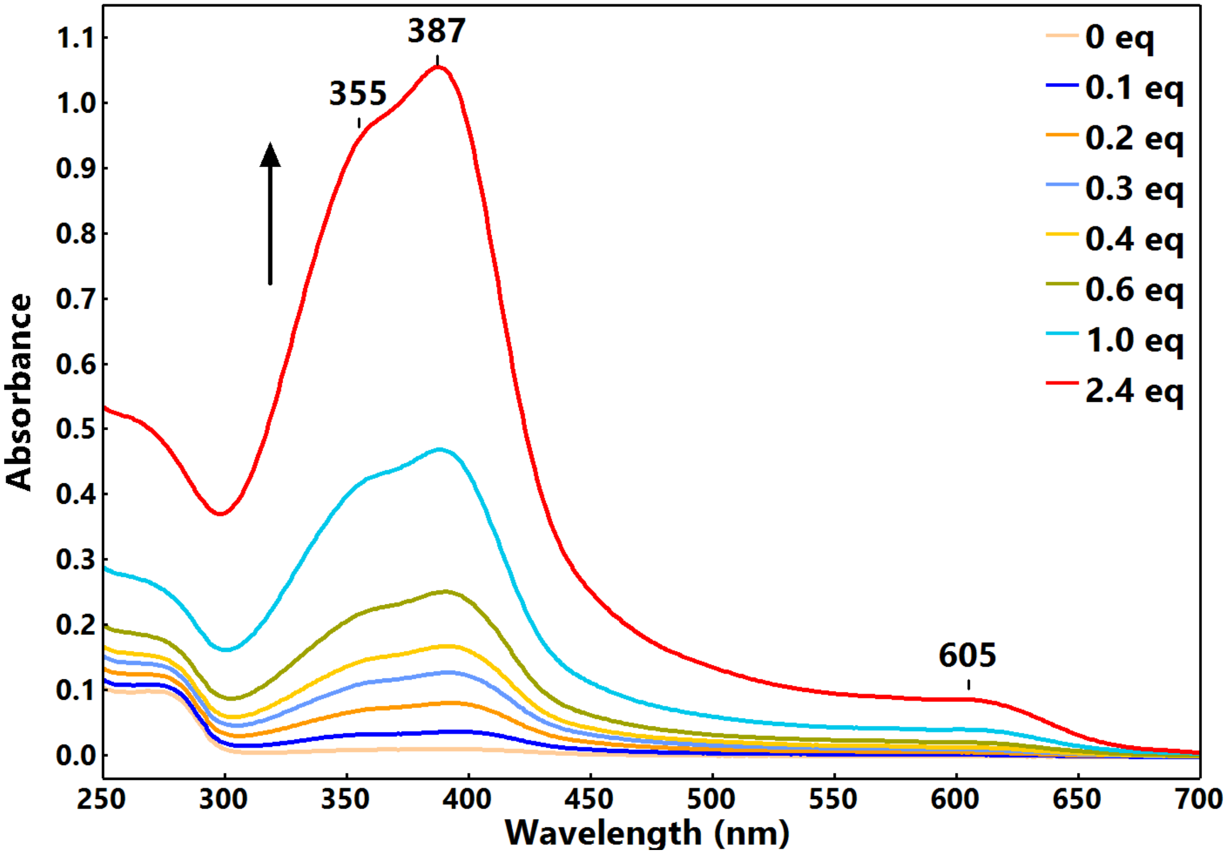

**Figure S10**. ***Pf*LCN exhibits little to no heme binding under oxidized aerobic conditions**. Heme titration of oxidized *Pf*LCN under aerobic conditions. Stocks of hydroxo hemin were spiked into a cuvette of 10 µM oxidized *Pf*LCN (pre-treated with 3 equivalents of $K_2IrCl_6$ for ~1 hour).

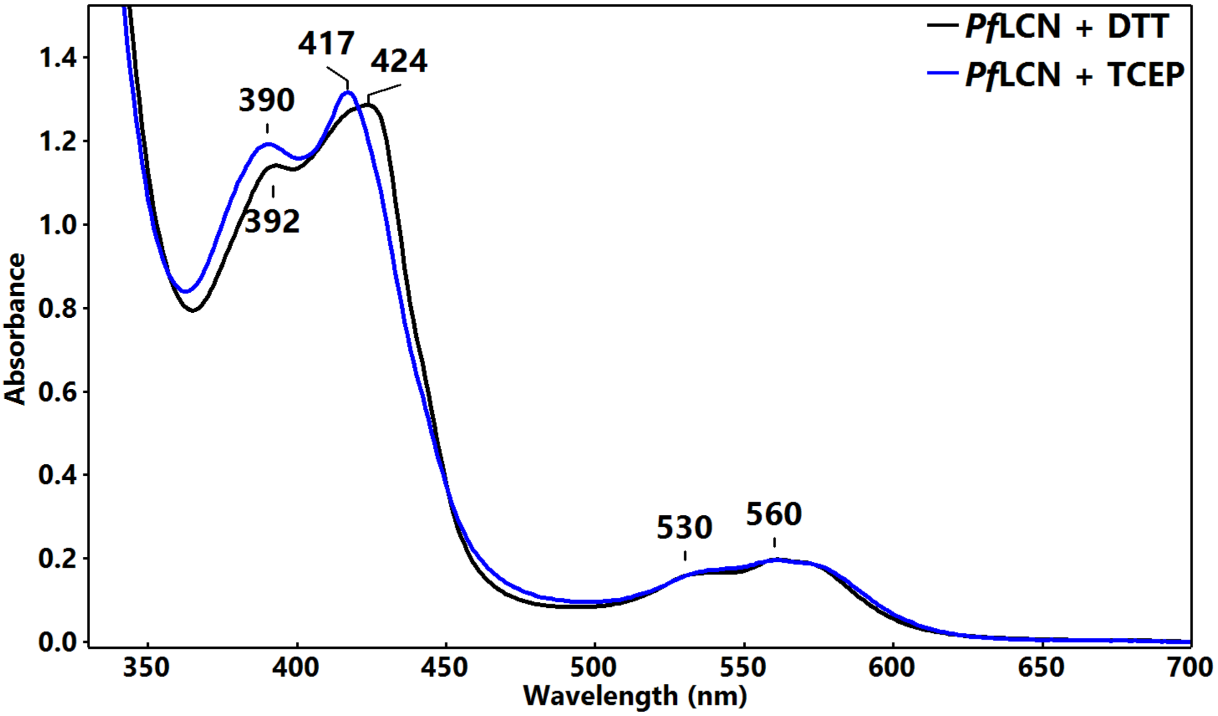

**Figure S11**. ***Pf*LCN binding occurs following pre-treatment with either DTT or TCEP to produce virtually the same species.** Typical spectra obtained following hemin addition to reduced *Pf*LCN suggesting that heme binding occurs under reducing conditions independent of reductant identity. Samples contained 15 µM *Pf*LCN reconstituted with 0.9 molar equivalents with hemin under anaerobic reducing conditions generated following pre-treatment with either 10 mM DTT or TCEP. It should be noted that both samples contained 300 µM sodium dithionite for use in another subsequent experiment.

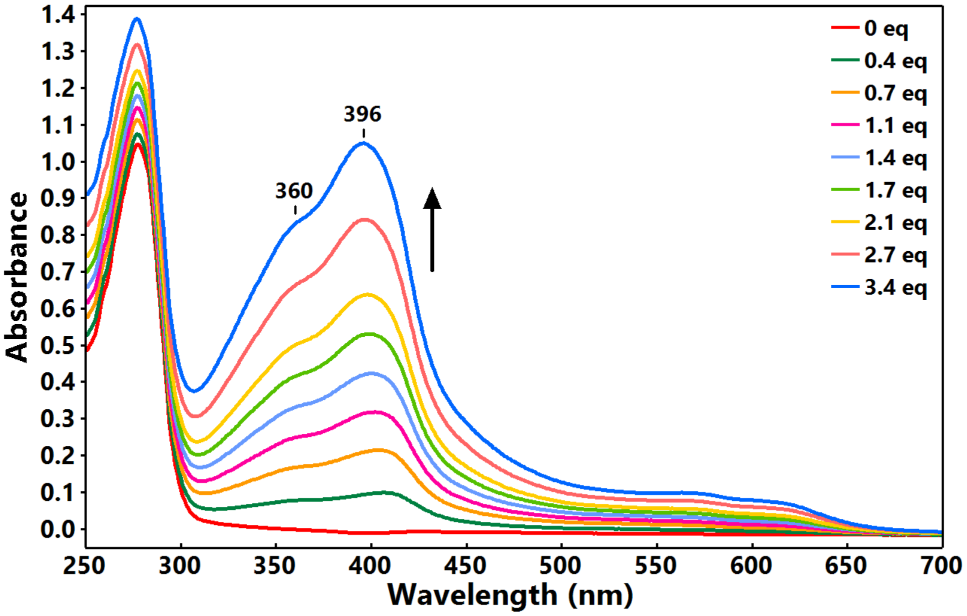

**Figure S12. The *Pf*LCN C∆A also exhibits little to no heme binding under oxidized aerobic conditions**. Heme titration of oxidized *Pf*LCN C∆A under aerobic conditions. Hydroxo hemin was spiked into a cuvette of 8 µM oxidized *Pf*LCN C∆A (pre-treated with 3 equivalents of $K_2IrCl_6$ for ~1 hour).

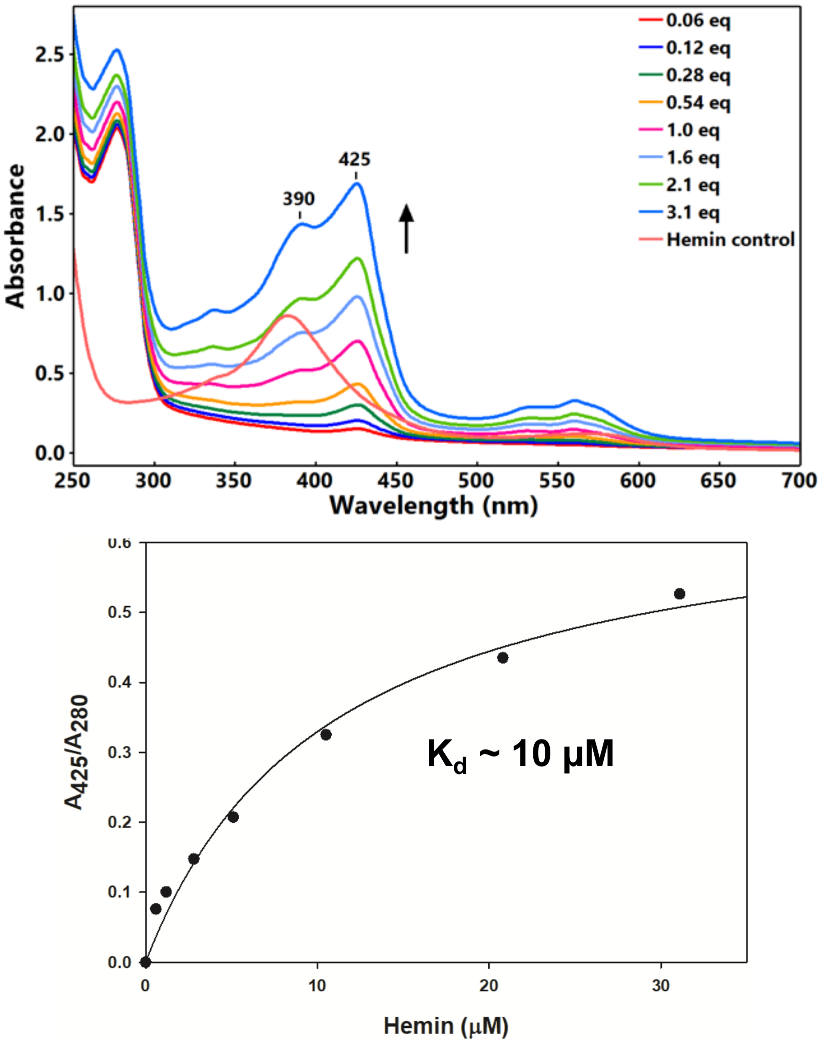

**Figure S13. Titration of hemin into anaerobically reduced the *Pf*LCN CΔA variant yield optical features reminiscent of wild-type *Pf*LCN indicative of heme binding.** Heme titration of reduced *Pf*LCN CΔA under anaerobic conditions. Stocks of hydroxo hemin (prepared in 0.1 M NaOH and diluted in 50 mM HEPES 300 mM NaCl pH = 8.0) were spiked into 10 µM of reduced *Pf*LCN CΔA in 50 mM HEPES 300 mM NaCl pH = 8.0 (pre-treated with 10 mM DTT for ~1 hour) at room temperature in the glovebox. Note the stepwise increase in soret band intensity at 425 nm followed by the increase in soret band intensity as excess hemin was added. For comparison a control sample of 30 µM hemin in 50 mM HEPES, 300 mM NaCl pH = 8.0 plus 10 mM DTT was prepared and analyzed. This feature exhibited a soret band $\lambda_{max}$ of 383 nm with little to no commonalities in the wild-type or CΔA variant *Pf*LCN spectra.

### Present Addresses

[#] D.M.A: LatchBio, San Francisco, CA, 94107, United States
[$] L.R.F.B.: Whitehead Institute of Biomedical Research, Cambridge, MA, 02141, United States.
[&] M.K.**–** Department of Tropical Medicine and Malaria, National Institute of Global Health and Medicine, Japan Institute for Health Security, Tokyo, Japan.
[~] K.T.O: *Independent Researcher, Cambridge, MA 02139, United States.*
[%] G.I.J.: Department of Physics, Carnegie Mellon University, Pittsburgh, PA 15213, United States
[∇] H.R.G.: Department of Chemistry, Stanford University, Palo Alto 94305, United States.

(7) R. Cammack, K. K. Rao, D. O. Hall, J. G. Moura, A. V. Xavier, M. Bruschi, J. Le Gall, A. Deville and J.-P. Gayda. Spectroscopic studies of the oxidation-reduction properties of three forms of

ferredoxin from Desulphovibrio gigas. *Biochimica et Biophysica Acta (BBA) - Protein Structure.* **1977,** 490 (2), 311-321.

(16) J. Abramson, J. Adler, J. Dunger, R. Evans, T. Green, A. Pritzel, O. Ronneberger, L. Willmore, A. J. Ballard, J. Bambrick, S. W. Bodenstein, D. A. Evans, C. C. Hung, M. O'Neill, D. Reiman, K. Tunyasuvunakool, Z. Wu, A. Zemgulyte, E. Arvaniti, C. Beattie, O. Bertolli, A. Bridgland, A. Cherepanov, M. Congreve, A. I. Cowen-Rivers, A. Cowie, M. Figurnov, F. B. Fuchs, H. Gladman, R. Jain, Y. A. Khan, C. M. R. Low, K. Perlin, A. Potapenko, P. Savy, S. Singh, A. Stecula, A. Thillaisundaram, C. Tong, S. Yakneen, E. D. Zhong, M. Zielinski, A. Zidek, V. Bapst, P. Kohli, M. Jaderberg, D. Hassabis and J. M. Jumper. Accurate structure prediction of biomolecular interactions with AlphaFold 3. *Nature.* **2024,** 630 (8016), 493-500.
